# The Cave Behind the Waterfall: Detecting Cryptic Pockets Where Collective Motions Converge

**DOI:** 10.64898/2026.12.11.773394

**Authors:** Michael Hawkins

**Affiliations:** Montague Bio LLC, Atlanta, GA

**Keywords:** cryptic pockets, allosteric sites, normal mode analysis, elastic network model, persistent homology, topological data analysis, druggability, structure-based drug discovery

## Abstract

Roughly 85% of human proteins look undruggable because their static structures show no obvious place for a drug to bind^1,2^. Many of these proteins contain cryptic pockets that open only as the protein moves. Molecular dynamics can reveal those openings, yet its computational cost rules it out for screening a broad target list. Machine-learning classifiers run quickly, but act as black boxes that flag residues without showing what motion opens the site or exporting open 3D coordinates to seed simulation and design. They can also miss pocket architectures absent from their training data. Here we introduce PocketParser, a transparent, physics-first system that detects cryptic pockets as coordinated opening events from a single drug-free structure. PocketParser models the soft collective motions a protein naturally prefers with an elastic network and uses persistent homology to verify which motions enclose a genuine cavity. Detection relies on physical mechanics, not a training set. The method works on proteins it has never seen and traces every predicted pocket to the specific structural motions and gating residues that open it. Featured protein runs finish in about 2.7 to 9.4 minutes on a standard CPU. From drug-free structures alone, PocketParser recovers the closed allosteric pocket of TEM-1 β-lactamase^3^, the 14-3-3σ fragment cavity^4^, the sealed sterol tunnel of NPC2^5^, and outer recognition grooves alongside a disulfide-locked β-sandwich core on TREM2^6–8^. Across 49 proteins with known binding sites, we find a clear division of labor. Motion in one region can pull open a pocket in another, and drug-binding sites concentrate where several independent opening motions converge in the same three-dimensional space. Tying each candidate site to the motions that open it gives simulation and experiment a concrete starting point.

**Graphical abstract:** From one unbound NPC2 structure (PDB 1NEP) to a ranked cryptic pocket, shown on the same protein structure and camera view. Soft collective modes deform the closed backbone, and persistent homology verifies that an enclosed cavity opens (cyan). The resulting drug-sized pocket encloses the experimentally bound sterol molecule (gold).

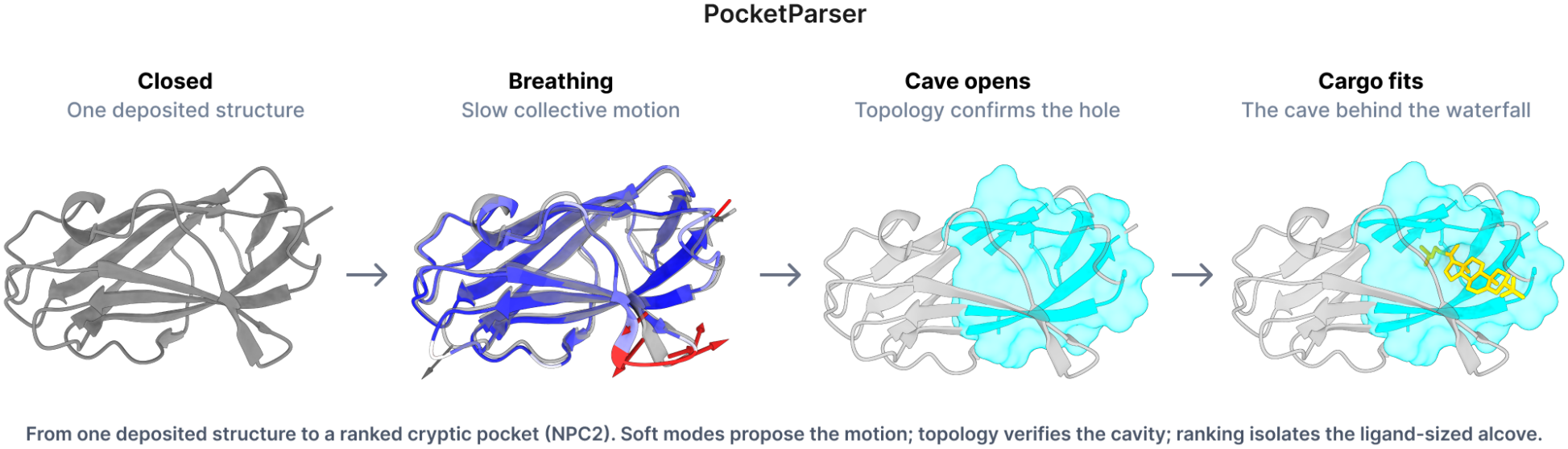

## Introduction

Small molecules remain the most desirable drugs. They can be taken as pills, reach intracellular targets, and cross the blood-brain barrier. Yet drug discovery still stalls on a deceptively simple question. Where can a small-molecule drug bind? Roughly 85% of human proteins are called “undruggable,” a value that reflects how few proteins show an obvious binding pocket in a static structure^1,2,9^. Many of those proteins have hidden pockets that are invisible in a stationary structure and open only as the protein moves. An experimental structure from crystallography or cryogenic electron microscopy (cryo-EM) usually captures a protein in a single dominant shape. This is like a photograph of a waterfall with a cave hidden behind a curtain of water^10^. The picture shows the wall of water, not the space that opens when the flow moves aside. As a protein flexes, sealed tunnels can unseal, surface grooves can widen, and adjacent surfaces can press together to form a crevice. KRAS was considered undruggable for decades until sotorasib showed that an oral drug could trap the Switch-II pocket on the G12C mutant, a site invisible in unbound structures^11,12^. Making that kind of discovery routine requires finding hidden drug-binding sites quickly across a clinical target portfolio and explaining clearly what motion opens each one.

Many existing computational tools leave a gap at that first step. Molecular dynamics (MD) simulations with cosolvent probes or enhanced sampling can reveal cryptic openings with full atomistic detail. They remain essential for validating small-molecule binding and guiding lead optimization, but their computational cost per target makes them impractical for screening a broad candidate list^13–16^. Machine-learning classifiers such as PocketMiner can run in seconds and flag protein residues that resemble cryptic sites in their training data. They cannot report which protein motion opens the site or generate an open structure, and they can miss pocket architectures absent from their training set^17,18^. Static geometry tools such as fpocket and SiteMap map cavities that are already open in a protein structure file. They require an externally generated conformational structure ensemble to detect sites that open only through movement^19,20^. Both residue classifiers and static geometry tools evaluate candidate patches in isolation. Doing so can miss openings that require several structural elements to move together. What is missing is a fast first-pass method that computes collective protein motion and the resulting binding site together.

PocketParser starts from the collective motions of a protein. Low-frequency collective modes depend primarily on overall 3D shape, not atomic force-field details^21,22^. We therefore model soft backbone breathing with an alpha-carbon elastic network on an unbound protein structure^23,24^ and use persistent homology to detect where that moving shape unseals an interior void or encloses a new loop^25–27^. Once topology verifies pocket candidates, an all-atom grid carves the connected empty space and marks the wall patches a small molecule could grip. A sealed tunnel, a widening groove, and two compressing surfaces leave distinct topological signatures, so each pocket class is evaluated by criteria matched to its geometry.

Conventional definitions identify a cryptic pocket after the fact by comparing a bound crystal structure to an unbound one and drawing a 5 Å contact shell around the ligand^2,14^. A small-molecule drug or fragment contacts only part of a broader moving pocket. Therefore, that contact shell measures the size of the chemical cargo, not the physical boundary of the opening. PocketParser treats an opening as an intrinsic property of the protein where a low-energy collective motion changes the connectivity of empty space. A small molecule can alter protein function only when it binds where it can modify how the protein moves^28^. Because a ligand gains the greatest mechanical leverage where several motions meet, druggable sites concentrate where independent opening motions converge in three-dimensional space. Motions can funnel into one central hub, open the same connected cavity along separate routes, nest a compact alcove inside a wider lining, or meet on a shared wall of residues. Both classical binding sites, such as active sites, and cryptic pockets sit at junctions of those collective movements, differing mainly in whether the cavity appears open in a static structure.

PocketParser organizes its output at three levels. A coordinated opening event groups pairwise structural motions that move together, such as two helices separating (helix separation) or neighboring β-strands moving apart and back (strand breathing), numbered in chain order. Each opening event exposes one or more pocket regions, which are the broader residue neighborhoods touched by those motions. Each pocket region is then segmented into drug-sized cohesive pockets. Multiple cohesive pockets inside a region or connected opening space outline nested alcoves, adjacent sub-chambers, or overlapping parts of that same opening.

When motion in one pocket region pulls open a pocket in another, the pipeline labels the first the driver region, labels the second the driven region, and records their mechanical coupling. Unlike spatial convergence, which pinpoints where a small molecule can bind, links from a driver region trace how motion travels from a hinge to a distant pocket.

From a single deposited structure, PocketParser returns drug-sized pockets tied directly to the motions that open them without requiring a training set. The Results examine four featured proteins that span different opening mechanisms and then evaluate 49 additional proteins with experimentally solved binding sites. Methods present the mathematical framework, and the Supplementary Information provides supporting tables and experimental protocols.

## Results

We first examine four drug-free protein structures that span distinct opening mechanisms (Table 1) and illustrate the three structural scopes of the pipeline (coordinated opening events COE-n, moving pocket regions PR-n, and drug-sized cohesive pockets CP-m; Fig. 1). Every calculation receives only the unbound structure. Solved bound structures and mutagenesis data are withheld during detection and are only used afterward for evaluation. PocketParser first groups coupled motions into moving pocket regions (ordered by regional motion support, with mechanical coupling between regions running from 0 to 1) and segments each region into cohesive pockets so every candidate site remains tied to the motion that opens it. Those PR-n and CP-m labels only index structural neighborhoods without specifying final binding-site priority. PocketParser then ranks non-overlapping cohesive pockets across the whole protein for experiment (Table 4), combining spatial convergence of independent motions, 3D cavity clearance, chemical interaction hot spots, and soft-mode variance share (Methods). Each cohesive pocket is evaluated against the 5 Å heavy-atom contacts of a single bound molecule, and each broader motion lining is evaluated against the combined contacts across all bound copies.

**Figure 1.**
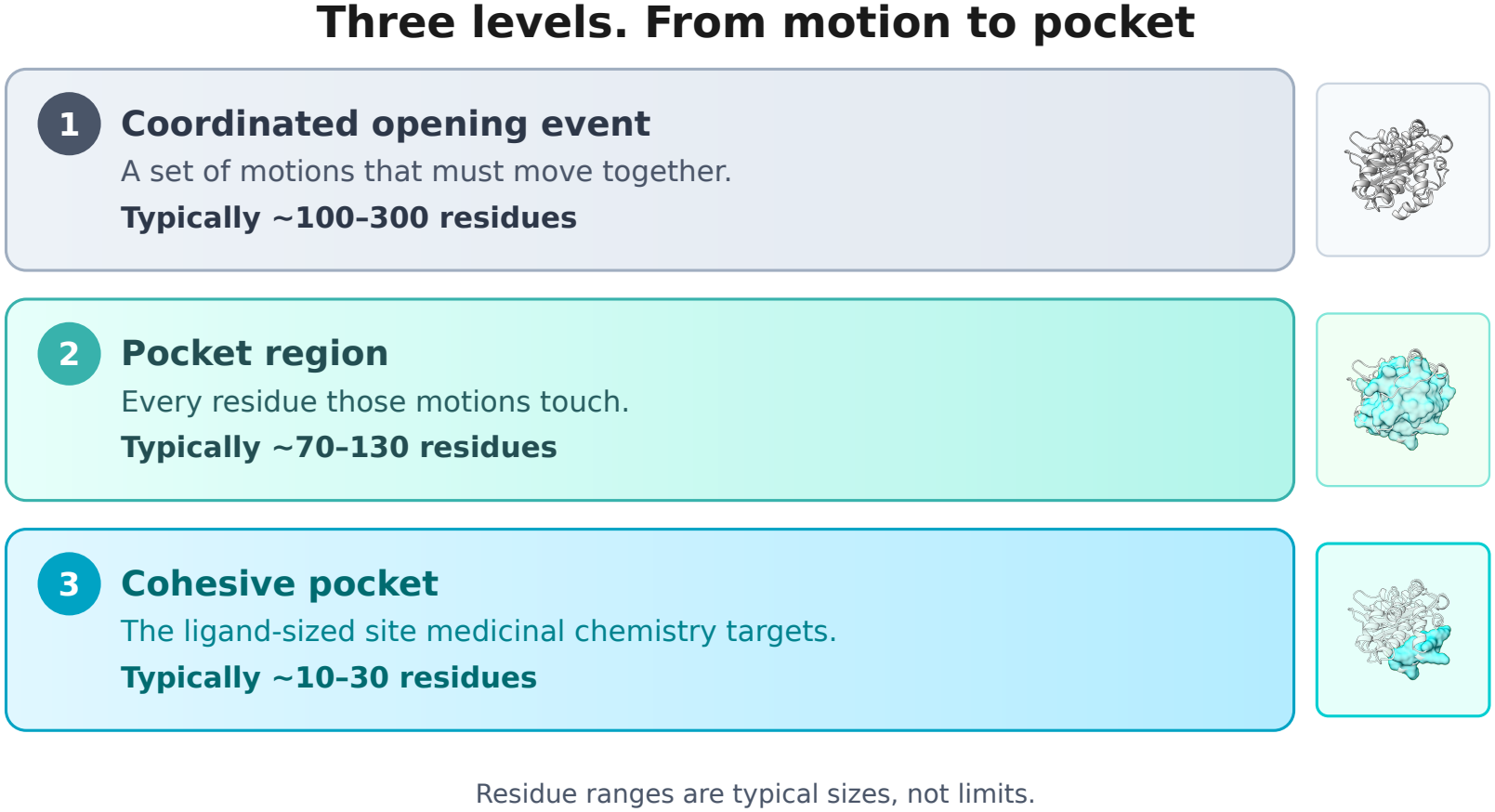
Three output scopes on unbound TEM-1 (1JWP). Cyan highlights each level on the same protein backbone, narrowing from 4 coupled motions in driver region PR-2 (115 residues) down to cohesive pocket CP-1 (41 residues). The opening event identifies collective variables for simulation, the pocket region defines the moving neighborhood, and the cohesive pocket isolates a drug-sized binding cavity. The H11–H12 allosteric site sits in pocket region PR-4 (Fig. 2).

**Table 1.** Featured validation summary across four unbound protein structures from three fold families. Columns summarize the structural challenge, how independent motions converge on the site, contact recovery against published experimental landmarks, and CPU runtime at 30 normal modes (sub-pocket breakdowns in Results; stage timing in Supplementary Information Fig. S5; TREM2 details in Table 2).

| Protein | PDB | Structural challenge | How motions converge | Known site recovery | Runtime |
|---|---|---|---|---|---|
| TEM-1 | 1JWP | Closed allosteric pocket | Two motions meet on the H11–H12 wall (PR-4 CP-1 and PR-1 CP-1) | 9/15 and 9/15 CBT contacts (7/15 shared wall)<sup>3</sup> | 9.3 min |
| 14-3-3σ | 1YZ5 | Rim pocket beside partner groove | Two motions open one pocket (PR-2 CP-3 and PR-3 CP-2) | 9/9 fragment contacts (9/9 shared wall)<sup>4</sup> | 9.4 min |
| NPC2 | 1NEP | Buried sterol cavity | Two motions open one tunnel (PR-1 CP-1 and PR-2 CP-1, 96% shared space) | 15/22 sterol-tunnel residues (9/22 shared wall)<sup>5</sup> | 3.2 min |
| TREM2 | 5UD7 | Outer grooves vs. crosslink-pinned core | Two surface grooves (PR-4 CP-1, PR-2 CP-1) and a disulfide-pinned β-sheet seam (PR-1/PR-5 CP-1) | Cholecalciferol patch, Asp86 groove, and buried Nasu-Hakola sites<sup>6,8</sup> | 2.7 min |

### A hidden allosteric pocket in TEM-1 β-lactamase

TEM-1 β-lactamase is a classic test case for cryptic-pocket discovery. Horn and Shoichet showed that the noncompetitive inhibitor CBT wedges apart helices H11 and H12 to open an allosteric pocket behind the central five-stranded β-sheet (bound crystal structure 1PZO)^3^. In the drug-free crystal structure (PDB 1JWP)^29^, helices H11 and H12 pack tightly against that sheet and leave the pocket closed. Static cavity finders such as SiteMap miss this site on 1JWP^20^, and CrypToth’s mixed-solvent simulation workflow detected no cryptic hotspot on 1JWP under its standard criteria^30^. In 1PZO, two copies of CBT contact 22 residues in total^3,14,17^. One copy (CBT 301, 15 contacts) sits deep between H11 and H12, and the second copy (CBT 300, 13 contacts) binds an adjacent pocket along the active-site wall, with 6 residues touching both molecules where they meet.

PocketParser maps 6 moving pocket regions on unbound 1JWP, with three convergent region-pair intersections across the enzyme. At the closed Horn site, central β-sheet breathing (PR-1) and H11–H12 helix separation (PR-4) converge from opposite sides of the pocket. On the opposite face along the active-site wall, cohesive pocket PR-5 CP-1 recovers 12 of the 13 contacts of CBT 300 (Supplementary Information S1).

Closer inspection of the Horn-site pair shows how two distinct motions open the H11–H12 pocket from opposite sides (Table 1; Fig. 2). On the sheet side, flexing of strands S1 through S4 exposes a pocket (PR-1 CP-1) behind the helices that recovers 9 of the 15 CBT 301 contacts. On the helix side, H11 and H12 pull apart to form a compact pocket (PR-4 CP-1) recovering 9 of the 15 contacts through a motion coupled to the neighboring sheet hinge. Those sheet-side and helix-side pockets share 20 residues along the boundary between H11–H12 and the β-sheet. Those 20 shared residues alone account for 7 of the 15 direct contacts of CBT 301 (Fig. 2; residue-level contact map in Supplementary Information S1 and Fig. S1).

**Figure 2.**
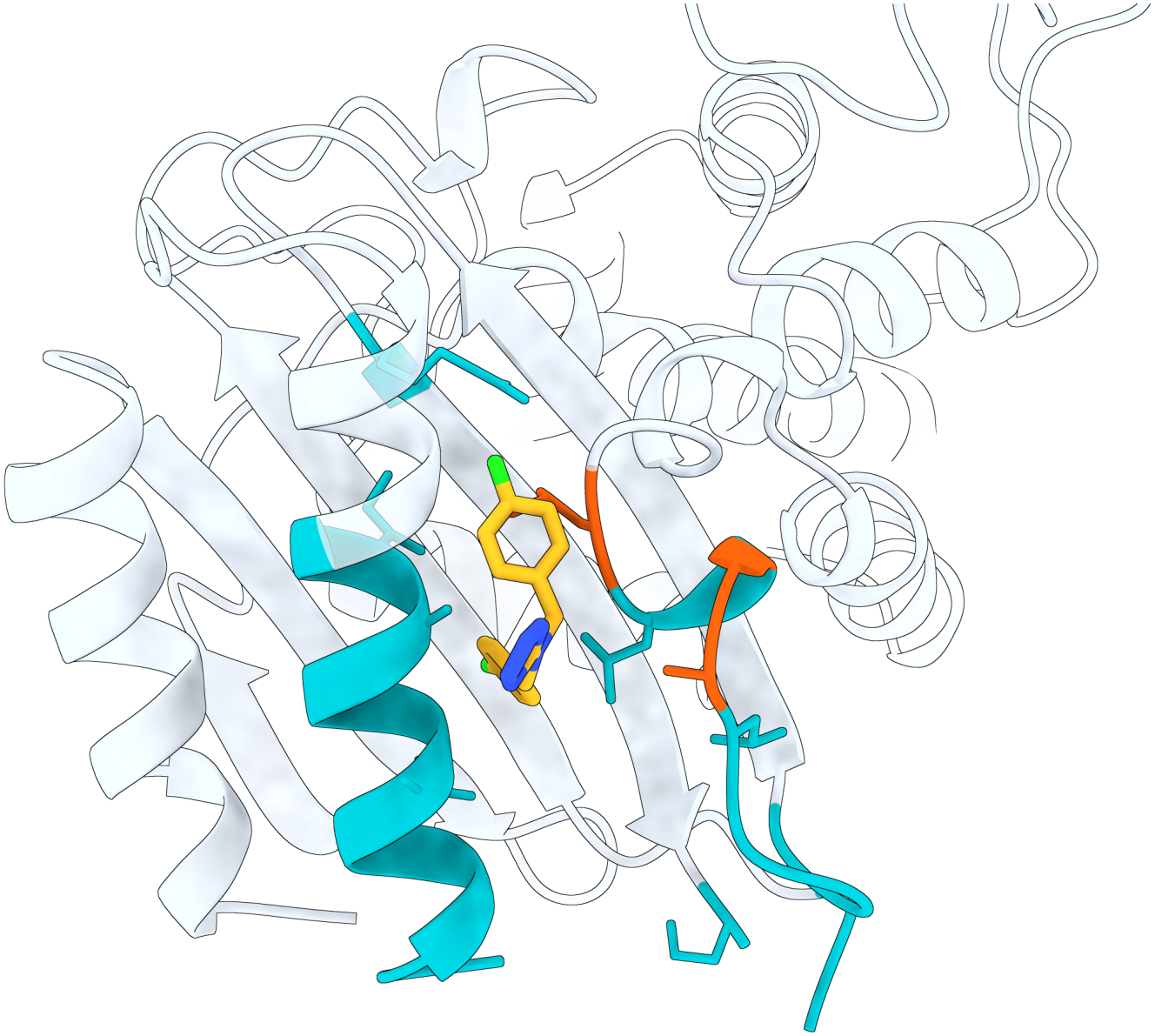
Opened H11–H12 allosteric pocket on TEM-1, evaluated against CBT 301 from 1PZO^3^. Helices H11 and H12 part along the coupled opening mode to enclose the bis(4-chlorobenzyl) aminotetrazole inhibitor CBT (yellow sticks) between the cyan helix wall and the mobile orange-and-cyan gating loop over the central β-sheet. The 20 residues shared between PR-1 CP-1 and PR-4 CP-1 recover 7 of 15 direct inhibitor contacts (sequence-aligned contact strip in Supplementary Information Fig. S1).

Open coordinates exported along this Horn-site motion part H11 and H12 wide enough for CBT to dock directly into the pocket (Supplementary Information S5.8). A single closed crystal structure is enough to recover both inhibitor zones and trace the coupled sheet-and-helix motion that opens the Horn site.

### An outer-rim fragment pocket and pocket classes on 14-3-3σ

14-3-3σ is an all-alpha adaptor protein that binds phosphoserine partner peptides along its central groove^31,32^, where molecular glues such as fusicoccin lock partner complexes in place^32,33^. Andlovic et al. discovered an allosteric pocket outside that central groove where fragment TCF199 wedges between helices H8 and H9 (bound structure PDB 8R0Z) and stabilizes a closed conformation^4^. In the drug-free crystal structure (PDB 1YZ5^34^), the outer rim between H8 and H9 forms only a shallow surface indentation away from the homodimer interface. On chain A of 1YZ5, PocketParser identifies 13 helix-separation motions grouped into 5 moving pocket regions, evaluated afterward against the 9 contact residues of bound TCF199.

At the C-terminal end of the subunit, two independent motions open into the same 3D space (94% volume overlap; Supplementary Information S2). A 31-residue C-terminal groove motion and a compact 11-residue H8–H9 helix-parting pocket each recover all 9 of 9 TCF199 contacts (Table 1). Their 11 shared boundary residues retain all 9 fragment contacts alongside 2 adjacent rim positions (Supplementary Information Fig. S2). Individual helix-separation motions recover at most 7 of the 9 contacts (7 for H2–H9 and 5 for H8–H9), so combining coupled normal modes is needed to capture the complete fragment pocket. Helix H9 forms a moving wall between the central phosphopeptide groove on its inner face and the TCF199 pocket on its outer face against H8. A fragment wedged between H8 and H9 braces that shared helix directly along the partner-binding groove. On the same structure, PocketParser also separates open-rimmed surface grooves like the H8–H9 site from buried interior cavities that stay closed in the unbound crystal and open to water only as the helices shift (Fig. 3; Supplementary Information Fig. S3).

**Figure 3.**
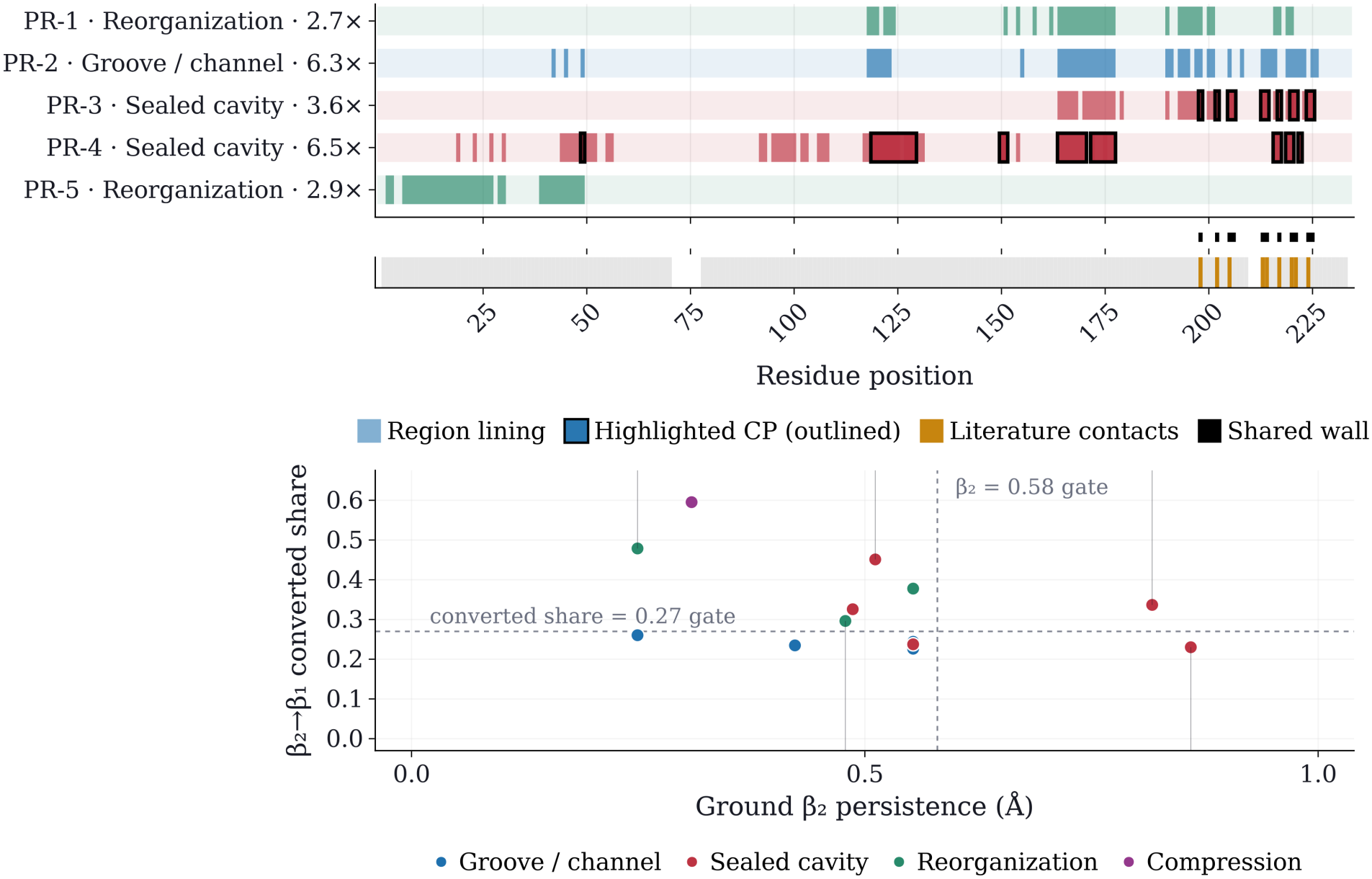
Pocket types on unbound 14-3-3σ (chain A of homodimer 1YZ5; the TCF199 pocket lies inside one chain). PocketParser classifies the C-terminal groove region (PR-2) as groove or channel openings and the H8–H9 and buried H3/H5/H7/H9 regions (PR-3 and PR-4) as sealed cavities. Outlined boxes mark the compact H8–H9 fragment pocket (PR-3 CP-2) and the buried H3/H5/H7/H9 cavity (PR-4 CP-1), and the slim track beneath the region map marks the shared H8–H9 boundary (PR-2/PR-3). Gold marks the 9 TCF199 contacts from bound structure 8R0Z^4^. The bottom panel plots every mechanism by unperturbed Betti-2 void persistence and void-to-channel transition share (Methods), with dashed sealed-cavity thresholds and H4–H5 labeled as the sealed volume source.

14-3-3σ functions as a homodimer in solution, so we also test how subunit assembly affects this outer-rim site (chains A and B; Supplementary Information S5.5). On chain A, PocketParser’s partner-contact check confirms that zero residues of the H8–H9 pocket touch chain B and removes an N-terminal groove blocked by the dimer interface. That leaves the H8–H9 site at #3 on the subunit shortlist (Table 4) behind the deep central peptide groove. A separate calculation on the intact 452-residue homodimer still recovers all 9 of 9 TCF199 contacts inside a 15-residue H8–H9 pocket on chain A (and 6 of 9 on chain B). Across the full dimer, large-scale flexing of the two phosphopeptide cradles dominates the softest modes and pushes this shallow outer-rim pocket to #10. PocketParser thus captures the complete fragment site in both single-chain and homodimeric calculations and links H8–H9 wedging directly to stabilization of the adjacent peptide-binding helix.

### A buried cholesterol tunnel in NPC2

NPC2 (Niemann-Pick type C2) binds free cholesterol inside the lysosome and hands it off to membrane-bound NPC1 for export across the lysosomal membrane, and loss of this transport tunnel causes Niemann-Pick disease type C^5^. We analyze chain A of drug-free 1NEP^35^ and evaluate later against the 22 tunnel-lining residues defined by Xu et al. from the cholesterol-3-O-sulfate complex 2HKA (excluding two backbone-only contacts). In the deposited crystal structure, the 130-residue immunoglobulin-like β-sandwich presents a closed outer surface with no sterol-sized opening into its buried core.

PocketParser shows that the β-sandwich breathes as a coupled unit to unseal that hidden interior tunnel. An interior 38-residue core-unsealing route and an outer 43-residue edge-strand breathing route join in one coordinated opening event to open the same buried chamber (96% 3D volume overlap; Table 1). One route tracks expansion of the buried hydrophobic core, and outer-strand breathing drives that opening (coupling 0.51) by pulling the tunnel mouth apart to water (Supplementary Information S3). At the tunnel entrance, PocketParser identifies the mobile gatekeeper residues singled out by Xu et al.^5^, including Trp109, Leu94, Val20, and Val38.

Those two tunnel pockets share 16 residues covering 9 of the 22 Xu tunnel contacts (Table 1). Their full linings recover 15 of 22 tunnel residues along the interior core route and 14 of 22 along the edge-strand route, reaching from entrance gatekeeper Trp109 down to deep hydrophobic anchors Val55, Val64, Phe66, and Trp122^5^. Inside that chamber, a nested 26-residue alcove isolates the deep nonpolar floor around Val64 and Phe66 where the sterol tail buries. Alignment of bound 2HKA onto unbound 1NEP places cholesterol-3-O-sulfate squarely inside the predicted tunnel (Fig. 4).

**Figure 4.**
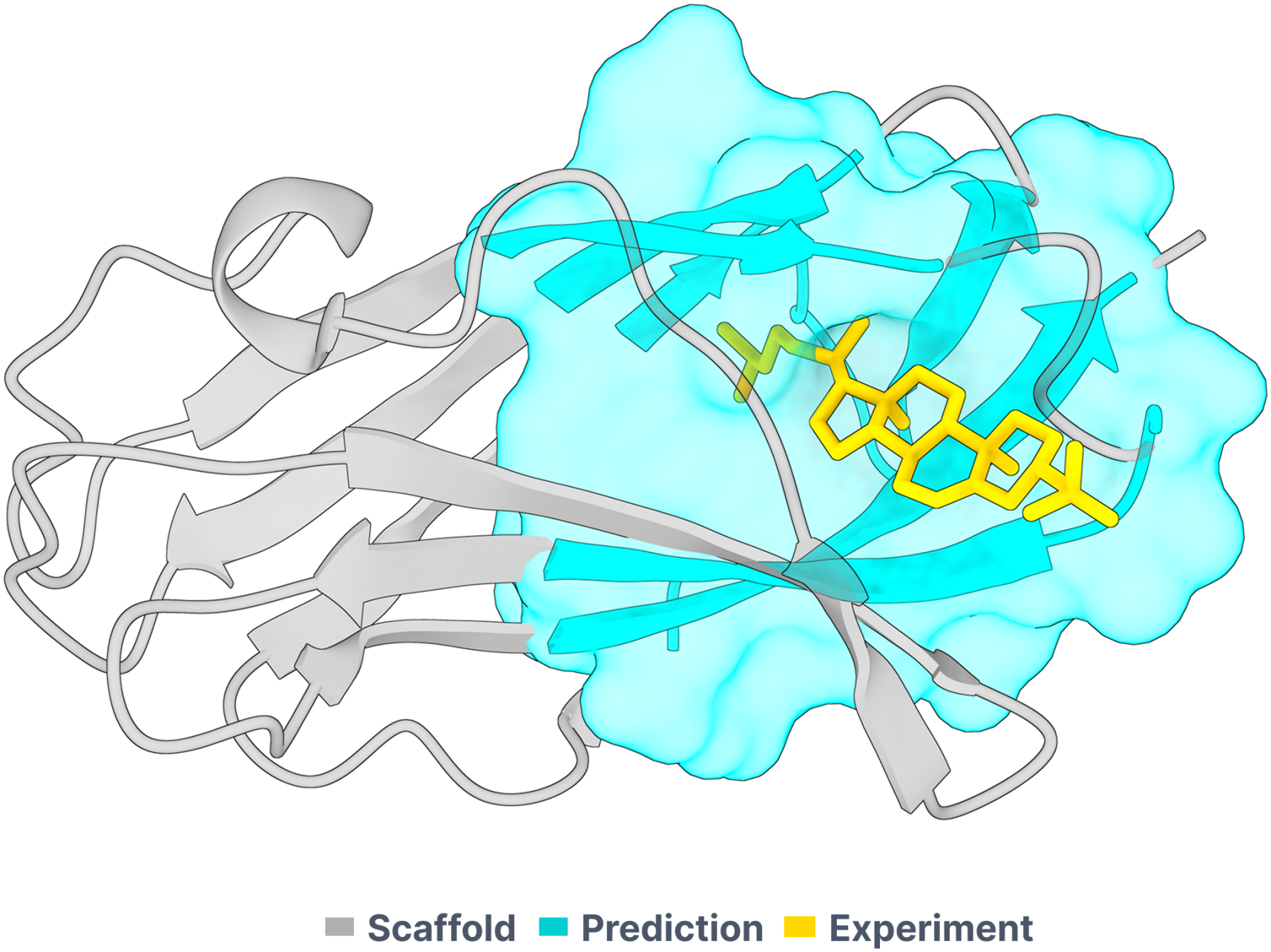
NPC2 sealed cholesterol tunnel on unbound 1NEP. Gray cartoon and translucent surface show the β-sandwich protein structure, cyan marks predicted drug-sized pocket CP-1 (rank 1), and gold sticks show experimental cholesterol-3-O-sulfate from 2HKA aligned onto unbound 1NEP. That pocket, which is also the top-ranked one, overlaps 15 of 22 tunnel-lining residues^5^. In the unbound crystal snapshot, the outer surface has no sterol-sized opening into the buried cavity.

This sterol tunnel takes the #1 spot on NPC2 (Table 4). In the unperturbed 1NEP coordinates, the surrounding walls crowd cholesterol-3-O-sulfate, and open coordinates exported along these breathing modes relieve that steric clash so the sterol fits cleanly inside the widened core (Supplementary Information S5.8). Even when a binding cavity has no mouth on the static surface, collective β-sandwich breathing reveals both the buried chamber and the specific side chains that gate its entrance.

### Outer recognition grooves and a disulfide-locked core in TREM2

TREM2 (triggering receptor expressed on myeloid cells 2) is a microglial receptor with no small-molecule bound crystal structure. Here it tests how PocketParser distinguishes surface recognition grooves from an interior β-sheet core held shut by disulfide bonds. On chain A of wild-type TREM2 (PDB 5UD7, 109 residues)^36^, human disease mutations split into two spatial groups^8,37^. Alzheimer’s disease risk variants R47H and R62H sit on the outer CDR loops and weaken binding to anionic phospholipids and apoE without disrupting folding^7,8,36^. Homozygous Nasu-Hakola disease and frontotemporal dementia mutations Y38C, W50C, T66M, and V126G sit inside the β-sheet sandwich and impair folding and cell-surface transport^8,38,39^. Peripheral buried variants outside that central seam, V27M and A28V, fold normally^40^. Monomeric extracellular-domain screens have yielded micromolar outer-loop binders, including cholecalciferol (6.4 μM)^6,7^ and synthetic agonists 4a (12.7 *μ*M) and T2K-014 (28.9 *μ*M, optimized to 0.83 *μ*M) near Asp86^41,42^ (crystal-packing notes in Supplementary Information S4).

On the outer surface, PocketParser finds 6 moving pocket regions across 5UD7 and separates an exposed hydrophobic patch from an adjacent breathing groove (Fig. 5; Table 2). The 18-residue cholecalciferol patch captures Trp44, Leu69 and Leu71, Arg47, and Trp70^6,7^. It already sits open and moves along only a single local loop mode. There is six-fold stronger collective breathing in the neighboring 24-residue Asp86 groove, which contains Phe74 and Asp86. Both outer sites are shallow, solvent-exposed grooves. That open geometry accounts for the micromolar affinity ceiling of extracellular-domain hits cholecalciferol, 4a, and T2K-014^6,41,42^ and their direct competition with endogenous phospholipids and apoE. The two outer grooves also breathe out of phase across the soft modes, so when one widens the other narrows, and ligands in the two grooves favor different conformations of the receptor.

**Figure 5.**
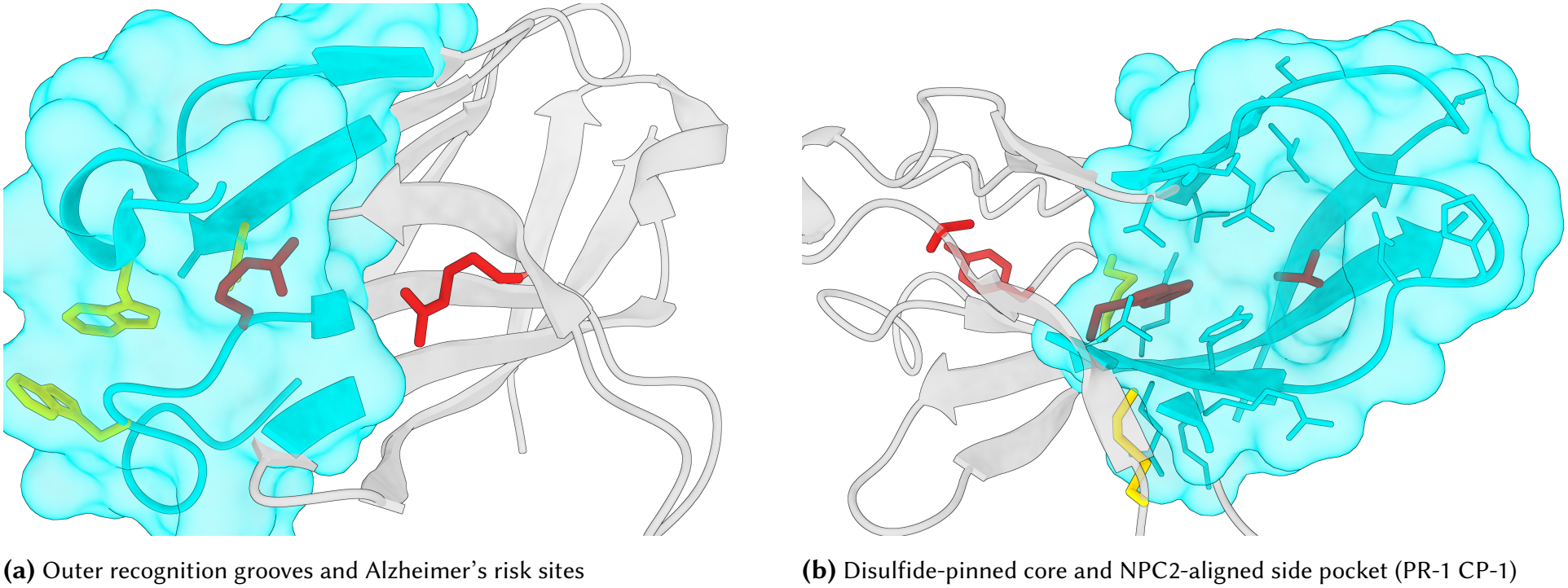
Outer recognition grooves and disulfide-pinned core on human TREM2 (PDB 5UD7, chain A). (a) Unbound 5UD7 showing the predicted outer recognition grooves (cyan ribbon and surface) on the immunoglobulin β-sandwich (gray), published agonist contact anchors Trp44, Trp70, and Asp86 (gold sticks), and surface Alzheimer’s risk variants Arg47 and Arg62 (red sticks). (b) View of the interior β-sandwich seam showing the central native disulfides Cys36–Cys110 and Cys51–Cys60 (gold sticks) braced by buried Nasu-Hakola misfolding positions Tyr38, Trp50, Thr66, and Val126 (red sticks). Together these crosslinks and buried side chains keep the core seam shut, restricting opening of the isolated domain to the NPC2-aligned side pocket (PR-1 CP-1, cyan ribbon, surface, and lining sticks; Supplementary Information S4.1).

**Table 2.** Three candidate sites on unbound human TREM2 (5UD7, chain A), comparing the exposed cholecalciferol patch (PR-4 CP-1), the breathing Asp86 groove (PR-2 CP-1), and the disulfide-pinned PR-1 CP-1 / PR-5 CP-1 seam aligned with NPC2’s sterol tunnel (full metrics in Supplementary Information S4.1).

| Property | PR-4 CP-1 (cholecalciferol patch) | PR-2 CP-1 (Asp86 groove) | PR-1 / PR-5 CP-1 (disulfide-pinned seam) |
|---|---|---|---|
| Where it sits | Outer CDR1/CDR2 lipid patch | Outer CDR2/CDR3 groove | Buried β-sandwich seam and side pocket |
| Size (span) | 18 residues (38–48, 68–72, 112–113) | 24 residues (30–36, 74–78, 82–86, 93–99) | 14 seam (50–52, 108–112, 118–123), 40 side pocket (7 shared) |
| Opening behavior | Already open in deposited crystal (1 local loop mode) | Widens across collective modes (6.6× opening) | Core pinned shut by Cys36–Cys110 and Cys51–Cys60; small side pocket only |
| Key residues | Trp44, Leu69, Leu71, Arg47 and Trp70 | Phe74 and Asp86 | Trp50, Arg52, Tyr108, Gln109, Cys110, Arg122, and Lys123 |
| Practical takeaway | Micromolar surface patch; competes with apoE and phospholipids | Breathing surface groove out of phase with the cholecalciferol patch; competes at outer surface | Favors bivalent biologics, complex interfaces, or W50C mutant rescue over core small molecules |

Inside the β-sheet sandwich, 15 collective modes bring two interior regions together along a 7-residue shared boundary (Trp50, Arg52, Tyr108, Gln109, Cys110, Arg122, and Lys123). That interior boundary aligns in three dimensions with the sterol-tunnel wall of homologous NPC2 (Fig. 4; Fig. 5; superposition metrics in Supplementary Information S4.1). NPC2 places its disulfide bonds near the outer rim so its β-sheets can part around a deep tunnel. Wild-type TREM2 encloses no interior cavity along its lower seam strand and holds the opposing β-sheets together through two central disulfide bonds, Cys36–Cys110 and Cys51–Cys60 (partially photoreduced in X-ray crystal 5UD7 yet intact in crystals 5ELI and 6Y6C^36,43^).

In all-atom simulation at physiological temperature with both native disulfide bonds intact, wild-type TREM2’s β-sandwich core stays shut (Supplementary Information S4.1). Opening of the single domain stops at a small side pocket near Arg62 that breathes out of phase with the outer loops (Fig. 5; Table 2). Every well-characterized Nasu-Hakola missense mutation in the immunoglobulin core hits one of four buried positions that maintain the seam^8,38,39^. Bulky Trp50 fills the upper core position occupied by small Ala53 in NPC2, and Val126 sits on the lower seam region aligned with NPC2’s entrance gate Val20. Nearby, Tyr38 and Thr66 brace the Cys36–Cys110 and Cys51–Cys60 crosslinks, where Y38C triggers disulfide-scrambled aggregates (Supplementary Information S4.1). TREM2 shows that PocketParser does more than flag flexible regions. Without any bound small-molecule structure, it distinguishes exposed, lipid-competing surface grooves from a disulfide-locked core where no deep small-molecule pocket can open on the wild-type receptor (Table 2).

### Spatial convergence and pocket recovery across 49 unbound proteins

We next test whether the convergence patterns seen on the four featured targets hold across 49 unbound structures from established cryptic-pocket benchmarks (Supplementary Information S5.1). These proteins span 88 to 764 residues across 40 sequence families at 40% identity, and 32 undergo broad domain motions. Each protein ran under identical settings on the drug-free structure alone and was evaluated against solved bound complexes^14,17^. Reference binding contacts were defined at 3.5 Å resolution or better as residues within 5 Å of a bound ligand that lose at least 1 Å^2^ of solvent-accessible surface (Supplementary Information S5.2, S5.6).

Using just the unbound structure, PocketParser tests every pair of pocket regions on each protein for spatial convergence and mechanical coupling (Table 3). Across all 49 proteins, region pairs linked by any of the four spatial convergence relationships land on the experimentally confirmed binding region far above random-pair baselines (Supplementary Information S5.6). Region pairs linked solely by a directed driver edge or shared gating residues fall on the binding region at background rates, separating force-transmitting hinges from 3D binding junctions.

**Table 3.** Spatial convergence versus non-convergent links across the 49-protein cohort. Each row counts region pairs linked by a blind structural relationship and reports the fraction landing on the experimentally confirmed binding region, alongside random region pairs on the same protein (Supplementary Information S5.6).

| Relationship between regions | Proteins with relationship (of 49) | Pairs on known binding region (random-pair baseline) |
|---|---|---|
| Several routes converge on one space | 28 | 89% (63%) |
| Different motions open the same connected space | 41 | 86% (56%) |
| A compact pocket nested inside a broader lining | 15 | 75% (45%) |
| Independent motions share a wall of residues | 44 | 73% (51%) |
| Regions share a gating pattern | 48 | 42% (47%) |
| A driver region linked to a driven region | 42 | 41% (47%) |

**Table 4.** Blind target-pocket shortlist accuracy and site footprint across the 49-protein cohort. The first row reports whole pocket regions holding at least half of the reference label, and the cohesive-pocket rows count a hit when a pocket lining (with any grouped connected-space partner) shares at least three residues or at least 25 percent of the reference set. Three-dimensional cavity carving narrows broad pocket regions into compact cohesive pockets, and target-pocket selection ranks non-overlapping drug-sized pockets from fixed physical criteria without using bound reference structures (connected-map region routing in Supplementary Information S5.3; scalar ablation and size-matched random-patch controls in Supplementary Information S5.7).

| Triage level | Median site footprint | Top 1 site (of 49 proteins) | Top 2 non-overlapping (of 49) | Top 3 non-overlapping (of 49) |
|---|---|---|---|---|
| Top pocket region (before 3D carving; ≥50% of label) | 96 residues (32% of chain) | 26 (53%) | n/a | n/a |
| Cohesive pockets in raw region order | 33 residues (11% of chain) | 30 (61%) | 43 (88%) | 45 (92%) |
| Target-pocket shortlist | 23 residues (7% of chain) | 40 (82%) | 45 (92%) | 46 (94%) |

Spatial convergence also acts within a single multi-mechanism region when several motions share normal modes and one cavity, as on p53 Y220C and KRAS G12C. Whole pocket regions span broad moving neighborhoods (96 residues on median, 32% of the chain). The top region captures the known binding site on 26 of 49 proteins (43 via connected-space or driver routing; Supplementary Information S5.3). All-atom cavity carving narrows those moving regions into compact cohesive pockets and ranks non-overlapping candidates by spatial convergence, cavity clearance, multi-probe hot spots, and soft-mode variance (Table 4). On the whole-protein shortlist, the top-ranked pocket hits the known binding site on 40 of 49 proteins (82%, up from 61% in raw region order; binomial *p* < 0.0001 vs. random 3D patches). Each top pick spans a median of 23 residues (7% of the chain), and recall reaches 45 proteins (92%) in the top two picks and 46 (94%) in the top three (Supplementary Information S5.7).

Every protein has at least one cohesive pocket recovering 3 or more known contact residues (median 12; Supplementary Information S5.4). One cohesive pocket isolates a single drug-sized chamber, so fractional recall reflects whether the reference label comes from one bound molecule or a union across many complexes (Supplementary Information S5.2). Single-pocket recall averages 0.60 across 13 single-crystal targets and 0.35 across 36 pooled multi-complex CryptoSite targets (0.42 overall). On drug-free KRAS G12C (PDB 4L8G), which omits coordinates for the disordered Switch-II loop, the covering region still ranks first against the curated Switch-II site (Supplementary Information S5.6).

## Discussion

Cryptic pockets arise from a two-stage physical hierarchy in which global 3D fold shape governs soft collective motions^21,22^ and local atomic packing carves the resulting cavities. From drug-free structures, PocketParser blends those two scales to recover closed allosteric pockets (TEM-1), fragment cavities across topological classes (14-3-3σ), sealed sterol tunnels (NPC2), and outer recognition grooves alongside a disulfide-locked β-sandwich core (TREM2).

### Convergent motions and small-molecule binding

A small molecule alters protein function only when it binds where it can stiffen or reshape collective motions^28,44^. That mechanical requirement explains the empirical split in Table 3. Driver links trace how force travels from a hinge to a distant pocket (on TEM-1, the central β-sheet hinge drives the H11–H12 pocket)^3^. Drug-binding sites concentrate where independent opening motions intersect in 3D space. Within each opening event, PocketParser separates moving secondary-structure elements, gating side chains at the pocket mouth, stationary floor or disulfide crosslinks, and carved 3D cavities (Methods). When separate opening motions meet, they form multi-route junctions and shared boundaries that no single motion produces on its own. Because these junctions come from the protein’s own movement, the same physical rules locate a binding site whether a drug ultimately inhibits, activates, or stabilizes the target.

Solved bound crystal structures across the cohort test directly whether real drugs bridge opposing walls to quiet collective motion (Methods; Supplementary Information S5.7). We aligned 99 solved bound structures onto 45 unbound cohort proteins, spanning 50 synthetic drugs and lead inhibitors, 14 small crystal-soak fragments, and 35 natural substrates, cofactors, and lipids. Synthetic drugs quench a median of 16.0% of Boltzmann-weighted pocket-opening variance, 11.4 times more than small fragments (1.4%, two-sided Mann-Whitney *p*= 0.0056), with natural substrates and cofactors at 8.6%. Molecules that bridge opposing pocket walls quench 13.8% of opening variance versus 0.7% for single-wall binders (*p*= 0.025). That gap holds when molecule size is held constant by heavy-atom count (partial Spearman correlation 0.65, *p* < 0.0001; Supplementary Information S5.7).

That empirical split reflects how a bound molecule engages moving protein walls. A small fragment resting on one pocket wall rides passively with that wall and leaves opposing motions free. A drug-sized scaffold that bridges opposing walls across a convergent junction clamps multiple soft modes at once and restricts mutational escape to residues needed for motion.

Focusing on 3D protein fold mechanics also explains why PocketParser avoids sequence-conservation filters. Conservation scores mainly flag frozen active-site residues. Evolution preserves a protein’s overall fold and slowest motions far more strongly than its sequence^22,45^. Allosteric pockets and resistance mutations often show weak sequence conservation even when they remain coupled to catalysis, as seen far from the active site in TEM-1^45,46^. Working directly from a 3D structure keeps those selective sites visible. It also applies across distant protein relatives such as NPC2 and TREM2, which share a β-sandwich fold despite very low sequence identity^5,8^.

NPC2, TEM-1, and TREM2 also show how covalent crosslink placement governs whether a convergent seam opens into a druggable cavity (Fig. 4; Fig. 5). NPC2 places its disulfides near the outer rim so buried cavities merge into a deep sterol tunnel, and TEM-1 packs H11–H12 non-covalently so thermal relaxation parts an openable allosteric pocket. Wild-type TREM2 locks the NPC2-aligned seam shut with central disulfides Cys36–Cys110 and Cys51–Cys60 plus buried Nasu-Hakola core residues, converting an ancestral lipid-binding fold into a rigid receptor scaffold^8,38,39^.

### Comparison with existing pocket methods

Computational pocket tools serve complementary stages of discovery (Table 5). Static geometry calculators (fpocket, SiteMap) map open cavities in seconds^19,20^, and machine-learning classifiers (PocketMiner) score 1D residue pocket propensity rapidly^17^. Mixed-solvent and enhanced-sampling MD workflows (CrypToth, SWISH-X) resolve explicit water, anharmonic side-chain reorganization, and binding free energies with GPU-cluster cost^30,47^. PocketParser bridges rapid static screening and atomistic simulation by exporting open 3D coordinates, collective opening variables, and topologically verified pockets in minutes on a standard CPU^22,48^.

**Table 5.** Comparison of PocketParser with static cavity tools, machine-learning residue classifiers, and atomistic simulation workflows.

| Capability or strength | Static geometry (fpocket, SiteMap) | ML residue classifiers (PocketMiner) | PocketParser (ANM + persistent homology) | Cosolvent / enhanced MD (CrypToth, SWISH-X) |
|---|---|---|---|---|
| Input required | Single structure | Single structure | Single drug-free structure | Structure, force field, and solvent probes |
| Typical wall time | Seconds | Seconds | About 1 to 29 min on a standard CPU | Days to weeks on a GPU cluster |
| Relies on training set | No | Yes | No | No |
| Fast census of open static cavities or proteome-wide residue propensity | Yes (open static cavities) | Yes (1D residue scores, including local side-chain gates) | Focuses on collective openings | No (too slow for large target sets) |
| Exports open 3D coordinates and opening motions without MD | No (requires external ensemble) | No (outputs 1D residue scores on static input) | Yes (open PDB frames, normal modes, and helix or strand pairs) | Yes (from atomistic trajectories) |
| Separates driving hinges from convergent 3D binding sites | No | No | Yes (driver links vs. multi-route spatial convergence and B<sub>2</sub> → B<sub>1</sub> gates) | Partial (via trajectory post-processing) |
| Captures anharmonic induced fit, local unfolding, and binding free energy | No | No | No (harmonic conformational selection) | Yes (explicit solvent and all-atom force field) |
| Primary role in a discovery workflow | Fast baseline cavity check on static structures | Rapid proteome-wide residue triage | First-pass open-receptor generation, mechanical triage, and MD or mutagenesis targeting | High-resolution ensemble refinement and free-energy estimation |

### Target choice, allosteric sign, and experimental design

Knowing when a protein lacks a deep small-molecule pocket is just as useful as finding one. On wild-type TREM2, PocketParser shows that the extracellular β-sandwich stays closed and leaves only shallow, lipid-competing surface grooves. That geometry matches drug-discovery outcomes on the receptor. Small molecules targeting the isolated extracellular domain hit a micromolar potency ceiling^6,41,42^. Stronger activity required moving beyond that single domain, either by using bivalent antibodies^43^ or by targeting a separate multi-chain site at the TREM2–DAP12 transmembrane bundle with VG-3927^49^. Mutant-specific cavities across Nasu-Hakola variants are analyzed in Supplementary Information S4.1.

Beyond locating a cavity, PocketParser measures how strongly a pocket’s breathing couples to a second binding site through signed allosteric coupling Ω(*A, B*) and its normalized correlation *ω*(*A, B*) (Methods). Across the featured proteins, that correlation separates co-opening routes (0.87 on 14-3-3σ) from opposing sites (-0.43 on TEM-1 and -0.40 between the TREM2 outer grooves). It also flags pockets decoupled from a primary groove (-0.06 between the 14-3-3σ H8–H9 site and its phosphopeptide clamp). Those signs point to distinct experimental tests. Opposing motion (Ω < 0) suggests testing allosteric inhibition by wedging the cryptic pocket open to compress the partner site. In-phase motion (Ω > 0) points toward conformational stabilization, activation, or chaperoning. Even at Ω > 0, however, a ligand on a shared catalytic wall can inhibit locally by shifting a nearby support residue, as Horn’s inhibitor shifts Arg244 on TEM-1^3^. Pockets with near-zero coupling (Ω ≈ 0) breathe independently of the primary site and mark locations where binding should cause minimal disturbance to native function.

Since PocketParser exports open-state coordinates alongside the motions that produce them, its output feeds directly into downstream simulations and experiments. Each pocket record includes the starting coordinates, open conformations, lining chemistry, and flexible gate residues. Soft normal modes provide natural search directions for flexible docking^22^. Named helix or strand pairs also supply collective variables for enhanced-sampling MD, which resolves explicit solvent and binding free energies^2,15,16^ (Supplementary Information S5.8). Exported driver and gate lists likewise nominate specific residues for site-directed mutagenesis.

### Computational cost and model limitations

The featured runs span 109 to 263 residues. Across a separate set of 67 structures (88 to 764 residues) run for compute characterization only, individual pipeline wall time spans 1.0 to 29.1 min (median 5.9 min), and peak resident memory spans 5.0 GB to 9.1 GB (median 6.7 GB) on a standard CPU without a GPU (Supplementary Methods SM.2). Single chains provide a uniform benchmark input, and intact biological assemblies also run directly to separate inter-subunit interfaces from intrachain pockets (Supplementary Information S5.5).

Coarse-grained harmonic normal modes sample collective conformational-selection directions around the starting conformational basin^22,48^ without giving timescales, explicit water thermodynamics, or barrier-crossing fold-switching transitions^50^. Those anharmonic regimes require downstream atomistic simulation (Supplementary Information S5.8). In addition, C*α* filtration can miss pockets gated solely by side-chain rotamers on a fixed backbone, crystal files missing disordered loops omit those atoms until modeled, and lipid-facing membrane exteriors lack lateral bilayer restraints.

## Conclusion

A folded protein is a mechanical network whose collective motions organize empty space into force-transmitting hinges and 3D binding junctions. Given one drug-free structure, PocketParser computes soft collective modes, verifies emerging cavities through persistent homology, and locates where independent motions converge on multi-route hubs, shared chambers, nested alcoves, and shared walls. Across 49 benchmark proteins and four featured targets from distinct structural families, PocketParser recovers closed allosteric, fragment, and sterol-transport cavities and resolves outer recognition grooves alongside a disulfide-locked β-sandwich core on TREM2. Its explicit mechanical roles and exported 3D open coordinates give atomistic simulation, small-molecule design, and experimental testing a concrete starting point.

## Methods

PocketParser detects cryptic pockets as **coordinated opening events** from a single drug-free structure. Soft collective modes of an elastic network propose candidate motions, and persistent homology verifies which motions enclose a cavity. Verified openings then combine into cooperative networks, pocket regions, and drug-sized cohesive pockets (Supplementary Information Fig. S4; Fig. 1). All steps run in Julia^51^ under identical default 30-mode settings across every protein in this study (output terms in Supplementary Methods SM.1; target details in Supplementary Information S1 to S4).

### Elastic network normal modes and stiffening

A protein in water sways continually around its resting shape in patterns governed by its overall 3D architecture. Protein dynamics are modeled with an anisotropic network model (ANM) that places one node at the alpha-carbon (C*α*) of each of the *N* amino acid residues. Any two residues *i* and *j* within cutoff distance *r*_*c*_ = 15.0 Å in the input structure are connected by a harmonic spring^52^ with total potential energy

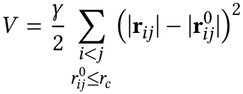

Here 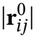 is the C*α* distance between residues *i* and *j* in the starting coordinates, |**r**_*ij*_| is their distance in a deformed shape, and *γ* is the spring stiffness opposing any stretch or compression between them. Any experimental structure sits at a minimum of *V* by construction 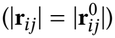, so normal modes are computed directly on deposited coordinates without prior force-field energy minimization^22,23^. The second partial derivatives of *V* with respect to the *x, y*, and *z* coordinates of all *N* residues form the 3*N* × 3*N* stiffness matrix (the Hessian **H**), whose normal modes come from the eigenvalue equation

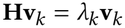

The first six modes have *λ*_*k*_ = 0 (three rigid translations and three rotations of the whole protein) and are discarded. Each remaining mode *k*, ordered from smallest to largest *λ*_*k*_, describes one independent collective motion. The eigenvector **v**_*k*_ gives a 3D arrow 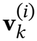 for each residue *i* that sets its direction and relative amplitude of motion, and the eigenvalue *λ*_*k*_ measures the spring stiffness opposing that collective sway. A small *λ*_*k*_ marks a soft, low-energy motion with large thermal swing 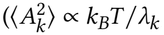, where *k*_*B*_ is Boltzmann’s constant and *T* is temperature)^23,24,48,53^. A bound small molecule acts like extra springs Δ**H**_drug_ linking the pocket residues it contacts. When a molecule touches only one rigid wall that moves as a block, those contacts barely stretch during the motion and the stiffness shift 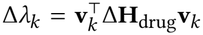 stays near zero. When the molecule bridges two opposing walls that pull apart or shear in mode *k*, its contacts resist the motion and raise the mode’s stiffness by Δ*λ*_*k*_ > 0. Each mode contributes thermal pocket-opening variance *w*_*k*_ = *S*(*A, k*)^2^/*λ*_*k*_, where *S*(*A, k*) measures how strongly mode *k* separates the pocket walls (defined below). Under spring coupling constant *c*, the fraction of thermal opening variance quenched by the bound molecule is

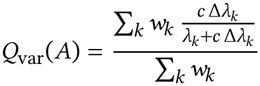

A collective mode moves much of the domain together, and a localized mode moves only a few surface residues. **Mode collectivity** *κ*_*k*_ measures what fraction of the *N* residues participate in mode *k*^53^.

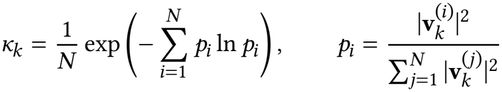

Here 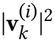 is the squared motion amplitude of residue *i* in mode *k*, so *p*_*i*_ is residue *i*’s share of the mode’s total motion (with ∑_*i*_ *p*_*i*_ = 1). Collectivity *κ*_k_ runs from 1/*N* when a single residue moves alone to 1 when all *N* residues move equally. Modes with low collectivity represent local surface motion and are excluded from the opening search.

### Thermal weighting and steric checks

A purely harmonic spring model permits unrealistic stretches if pushed too far. Each sampled displacement of amplitude *A* (in angstroms) along mode *k* therefore receives a Boltzmann weight with a quartic anharmonic penalty,

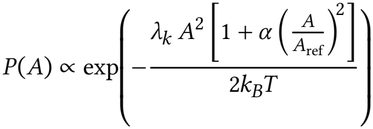

Here *λ*_*k*_*A*^2^/2 is the harmonic spring energy of pushing mode *k* by distance *A, k*_*B*_*T* is the thermal energy at room temperature, and the dimensionless constant *α* = 0.16 together with the reference distance *A*_ref_ = 7.2 Å steepens the energy cost once *A* approaches or exceeds *A*_ref_. Perturbed conformations are also checked for backbone bond-length, bond-angle, and steric-clash violations to exclude physically implausible shapes. These weights govern which conformations enter the topological ensemble and measure thermal accessibility along sampled modes.

### Multi-mode open conformations

A buried pocket often opens through several collective motions at once, such as two helices parting as an adjacent loop swings clear. When a candidate opening appears across *m* modes {*k*_1_, *k*_2_, …, *k*_*m*_}, its combined open-state C*α* coordinates **r**_open_ are built from the initial coordinates **r**_0_ by summing those modes,

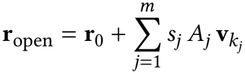

For each contributing mode *k*_*j*_ with motion pattern 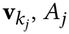, *A*_*j*_ *is the displacement distance (held above a fixed minimum floor across all runs), and s*_*j*_ = +1 or −1 selects the half-cycle of the mode that opens the cavity under differential persistent homology. Orthogonality of normal modes keeps the combined displacement well-defined. Normal modes are computed on C*α* atoms. Cavity carving and coordinate export then place all heavy atoms back onto the deformed backbone, relax local steric clashes, and retain the open frame with the clearest entrance and enclosed chamber.

### Cavity volume and enclosure

Pocket volumes are measured on a 3D grid of 0.7 Å cubes around the pocket walls. A grid cube counts as empty when a 1.4 Å water-sized sphere placed at its center does not collide with any protein atom, and it belongs to a pocket when surrounding protein blocks more than half of the sightlines within 10 Å. The pocket volume is the connected group of pocket cubes nearest the site center, and its sealed portion is the subset a water probe cannot reach from outside solvent along any open path. Mean enclosure, entrance radius, and sealed volume are recorded for each pocket.

Multi-mode open coordinates show how far a pocket opens through harmonic motion around the input structure. Elastic normal modes do not cross energy barriers into another conformational state or model local induced fit around a bound molecule, so these displacements give a conservative lower bound on how wide the pocket can open.

### Persistent homology and differential persistence

At the C*α* resolution of the elastic network, a protein structure forms a three-dimensional point cloud with one point per residue. Topological data analysis tracks how loops and enclosed voids appear and vanish across length scales in that point cloud. A closed ring of residues around an open channel registers as a one-dimensional loop (Betti-1), and a closed shell of residues around an interior chamber registers as a two-dimensional void (Betti-2). When normal-mode motions shift the C*α* positions, a cryptic opening registers as a persistent loop or void absent from the unperturbed structure.

Candidate cavities are verified using persistent homology within a local neighborhood of the pocket. It starts with a sphere inflating around every C*α* atom at once (the alpha filtration). Each loop or void has a birth radius *ϵ*_*b*_, where growing spheres around its rim first touch to close a ring or shell, and a death radius *ϵ*_*d*_, where the spheres grow large enough to fill the empty interior. The span *ϵ*_*d*_ − *ϵ*_*b*_ is the feature’s persistence. Large cavities survive across a wide span of radii, and small geometric ripples appear and vanish within a narrow span. By the nerve theorem, a Betti-2 feature of the alpha filtration encloses a genuine three-dimensional void^54,55^. Homology is computed over **F**_2_ with Ripserer.jl^56,57^, and lining residues are traced from representative cycles^55,58,59^.

**Betti-1 persistence** (a closed ring of residues framing a pocket mouth or channel) captures the boundary of an open binding site. A residue set with high Betti-1 persistence forms an enclosed rim at a characteristic scale and distinguishes a true pocket from a flat patch or shallow dent regardless of pocket shape, size, or convexity. **Betti-2 persistence** (a closed shell of residues around a sealed interior chamber) marks deeply buried voids.

Persistent homology is evaluated at finite displacements along each mode, which captures three physical openings that a local derivative on the static structure misses. First, a seam packed tightly shut in the input snapshot has zero starting cavity to differentiate, and its entrance appears only once parting walls clear the width of a water molecule. Second, a buried chamber unseals across whichever wall swings widest at finite motion, even if another wall looks thinner in the starting coordinates. Third, two helices or strands sliding past each other produce zero volume change at zero displacement and open space only after a finite shift.

**Differential persistence** compares the persistence diagram of each deformed conformation against that of the unperturbed input structure. Loops and voids already present in the starting coordinates mark pockets that appear open in the static snapshot. Loops and voids that appear or grow strongly in the deformed state mark cryptic openings exposed by the motion itself. Genuine cavities outlast short-lived geometric noise^25,27^ and recur across multiple deformed shapes. Flat patches and shallow surface dents fail this test because no closed ring or shell of residues surrounds them, yet true pockets do not need to be spherical, compact, or convex.

### Void unsealing and persistence amplification

When a buried chamber opens to solvent, its topological dimension changes. An enclosed void (Betti-2) in the starting structure becomes an open entrance ring (Betti-1) once the deformed conformation parts one side of the surrounding residue shell. This B_2_ → B_1_ transition marks a sealed cavity opening to solvent. Each starting void and opened ring are matched by the lining residues they share.

**Persistence amplification** *A*_amp_ measures how much the opened entrance loop outlasts the initial sealed void it came from,

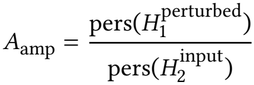

Here 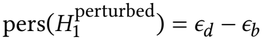 is the radius span (in angstroms) over which the opened entrance ring survives in the deformed structure, and 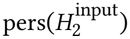 is the radius span of the sealed void in the unperturbed coordinates. Physically, a cramped starting void fills in quickly as the spheres grow, and parting the walls opens a wider mouth that survives across larger radii. Values of *A*_amp_ well above 1 therefore mark a pocket that widens substantially as the protein moves, which strengthens its ranking score. Compression pockets can reach high ratios when motion builds a wide rim from a tiny starting gap, and sealed cavities pair moderate amplification with many B_2_ → B_1_ unsealing transitions. That unsealing share and the input Betti-2 persistence form the two axes in Fig. 3.

### Pocket types and solvent burial

**Axis 1 (topological mechanism)** classifies *how* a pocket forms from its persistent homology signatures into one of five types. Each opening is scored against all five types at once and assigned to the strongest match.

| Type | Topological signature | Physical mechanism |
|---|---|---|
| Sealed cavity | High initial B<sub>2</sub>, many opening transitions | Interior void in the input structure unseals when surrounding elements move |
| Compression | Low initial B<sub>2</sub>, high B<sub>1</sub>, newly formed loops | Facing surfaces move closer to enclose a new pocket |
| Groove/channel | Moderate B<sub>1</sub>, few transitions | Open surface groove widens or reshapes as the protein moves |
| Reorganization | Many opening *and* closing transitions, low initial B<sub>2</sub> | Surrounding elements rearrange to form a pocket where no void sat in the input structure |
| Minimal topology | Low B<sub>1</sub>, few or no transitions | Weak boundary loop with no void-to-loop transition |

Beyond the topological signatures, the character of the lining motion itself distinguishes classes. The system decomposes each cross-element displacement into breathing, hinge, shear, and local flexing components and records whether cavity opening is one-sided (the pocket opens on one half-cycle of the mode and closes on the opposite swing) or two-sided (shear or flexing opens space in both directions from the input coordinates).

**Axis 2 (solvent accessibility)** classifies *where* a pocket is from its mean residue burial score.

| Tier | Physical meaning |
|---|---|
| Buried | Driven from the core, where a small molecule must enter the protein interior |
| Partially exposed | Mixed burial, reachable without major rearrangement |
| Surface | The lining residues face the solvent in the input structure |

Burial and topology are treated as separate descriptors and not fused into a single label. That separation distinguishes deep interior cavities (NPC2-class) from surface-facing sealed openings gated by interior strand dynamics (TREM2-class).

### Candidate opening search

PocketParser proposes candidate openings through a whole-chain mode sweep and five element-level detectors that target distinct ways protein motion opens space.

1. **Mode ensemble sweep**. Cavities that appear anywhere in the chain as the structure is perturbed along its soft modes.
2. **Helix separation**. Inter-helical cavities from mode-induced separation.
3. **Strand breathing**. Pockets at *β*-strand interfaces opened by sheet breathing.
4. **Cross-interface**. Mixed helix-strand interface motions.
5. **Loop displacement**. Large loop swings that uncover buried residues.
6. **Burial change**. Residue neighborhoods that lose local packing as the structure opens.

Three auxiliary analyses (aromatic side-chain gating, Miyazawa-Jernigan native contact disruption^60^, and contact-graph domain-boundary detection) annotate existing openings without proposing separate candidates. All candidates must pass topological verification before entering cooperative networks, pocket regions, and cohesive pockets. On the four featured targets, every ranked mechanism comes from helix separation or strand breathing.

### Compositional grammar and opening events

The name PocketParser comes from formal compositional grammar, where complex structures are built from smaller parts by explicit rules. Each verified opening receives a readable element-pair identifier (for example, H11–H12 for a separation between the eleventh and twelfth helices). Under Montague’s compositional principle, where the meaning of a complex expression is built by explicit rules from the meanings of its parts^61^, elementary pairwise motions combine by explicit rules into coordinated opening events. Events open pocket regions, and pocket regions segment into cohesive pockets. Each tier records the lower-level objects it was built from, so every reported site traces back to its physical measurements.

Each mechanism record is structured as a single opening event with separate attributes attached to it, modeled on neo-Davidsonian event semantics^62,63^. The core event is the opening itself, and the moving secondary-structure elements, driving normal modes, lining residues, persistent-homology evidence, and detection score are stored as independent fields on that event. Later relational findings, such as coupling to a partner motion or directional motion across a shared boundary, attach to the same record without altering its intrinsic fields. Event records also preserve roles that depend on context. A single residue can serve as a mobile entrance gate in one opening and a stationary floor anchor in a neighboring pocket. Statistical protein language models learn amino-acid token correlations without modeling force or empty space, and static residue graphs reduce collective openings to pairwise edges. An event grammar builds conformational mechanics from explicit physical rules so every step from motion to binding site can be traced.

Secondary-structure indices inside mechanism identifiers follow the order in which helices and strands appear along the input chain (H11–H12 denotes the eleventh and twelfth helices of the input coordinate file). Helix and strand numbering can vary across publications and crystal forms, so all comparisons with published sites in this paper are computed by residue number.

### Cooperative motion networks and allosteric coupling

Two motions interact across the frontier of residues that face each other between their linings. The pipeline compares that frontier against typical residue pairs at the same separation distance within the same protein. That normalization removes rigid-body shifts and baseline elastic-network smoothness. Relative displacement along the inter-residue line measures how strongly the two sides separate (**breathing**). Directional asymmetry along that line distinguishes a driving motion from a responding one. **Displacement coherence** measures how consistently the two elements move together in phase.

Two motions receive a network link when both their mechanical coupling and their spatial overlap stand well above typical pairs in the same protein. Connected groups of linked motions are then scored from coupling strength, shared phase, agreement across detectors, and consistent directed paths. Region roles and driver-to-pocket links are assigned from measured cavity character, driver strength, and cross-region coupling **before** final ranking and are stored directly on the coordinated opening event. A modest local opening that couples strongly to a clear driving hinge inherits bounded support from that driver, and weakly coupled regions stay independent. When several pocket regions border the same open chamber, PocketParser compares their carved cavities on matched conformations so one physical pocket is not split across modes.

PocketParser also measures **signed allosteric coupling** between any two sites *A* and *B* (two pockets, or a cryptic pocket and a known functional site) to test whether breathing at one site pulls open or squeezes the other across shared soft modes. First, for a single site *A* spanned by *N*_*A*_ cross-pocket C*α* residue pairs (*i, j*), the directional breathing rate along mode *k* is

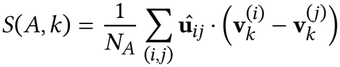

Here 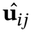 is the unit arrow pointing from residue *j* to residue *i* across the pocket in the starting structure, and 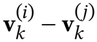 is the relative motion of those two residues in mode *k*. Their dot product is positive when mode *k* pulls the pocket walls apart and negative when it pushes them together. The sum of *S*(*A, k*) *S*(*B, k*) weighted by each mode’s flexibility 1/*λ*_*k*_ defines the signed coupling Ω(*A, B*) and its normalized correlation *ω*(*A, B*) on a −1 to +1 scale,

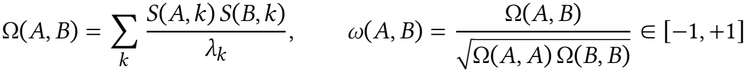

In the denominator, Ω(*A, A*) = ∑_*k*_ *S*(*A, k*)^2^/*λ*_*k*_ is site *A*’s own breathing compliance. If any eigenvector **v**_*k*_ is negated, *S*(*A, k*) and *S*(*B, k*) flip sign together, so Ω(*A, B*) and *ω*(*A, B*) stay unchanged, and rigid-body motion cancels in 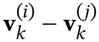. Positive values (Ω > 0, *ω* > 0) mean the two sites widen together in phase, negative values (Ω < 0, *ω* < 0) mean opposing motion where opening one compresses the other, and near-zero values (Ω ≈ 0) mark mechanically independent pockets.

### Pocket regions and linings

PocketParser scores each residue from its physical motion, the persistence of the topological cycles it borders^27^, and how far the deformed persistence diagram shifts from the starting diagram under the Wasserstein distance^64,65^. Residues supported by both physical motion and persistent homology receive higher weight than residues flagged by one signal alone.

Mechanisms are grouped into a pocket region when their motion fingerprints match and their spatial overlap exceeds the random-pair expectation. That criterion keeps compact sealed cavities separate from broad surface neighborhoods.

Each pocket region receives a functional role from its cavity character and motion-driver character. A **pocket** has strong cavity character and motion support. A **driven pocket** opens through a link from a driver region, and a **self-opening region** contains all of its supporting motions internally. A **cooperative region** both forms a cavity and drives a partner region. A **driver** transmits motion to other regions without forming a small-molecule cavity of its own, and **conformational** or **ambiguous** regions show coordinated motion without a clear binding site. Regions without a clear site are not promoted as cryptic pockets. Within each pocket region, residues that recur across contributing mechanisms form the region’s consensus lining, and per-residue participation scores are written to the input coordinate file.

### Cohesive pockets and site ranking

Mechanisms are ranked from multi-mode persistence, topological transition strength, displacement stability, cooperative coupling, and pocket druggability. Pocket regions are ordered by **Pocket quality** (cavity chemistry and enclosure across the region) and **Motion evidence** (normal-mode and topological support for the opening), alongside the standalone Detection score.

Cohesive pockets are drug-sized binding sites carved from the connected empty space of each verified opening. When several candidate linings surround the same chamber, PocketParser keeps the better-enclosed wall. Each cohesive pocket receives a **Site score** from wall enclosure, burial, mechanism agreement, lining chemistry, and how well its cavity geometry fits its assigned pocket class. Within each region, cohesive pockets are ordered for inspection by **Lining fit** (burial, chemical grip, and entrance width) and wall enclosure. Across the whole protein, target-pocket selection orders non-overlapping cohesive pockets into a testing shortlist from multi-route spatial convergence, three-dimensional cavity clearance, multi-probe interaction hot spots, and soft-mode variance share. Contiguous dual-route or nested chambers are grouped so each shortlist entry represents one physical site.

Interaction hot spots are mapped inside each open pocket by placing seven small chemical probes (benzene, isobutane, methanol, acetamide, N-methylacetamide, acetate, and methylammonium) across twelve orientations per grid point. Each placement scores hydrophobic contact, hydrogen bonds, salt bridges, and the penalty for burying an unmatched polar group without water (parameters in Supplementary Methods SM.1). Raw atom-pair sums omit entropic costs and run more negative than experimental fragment binding free energies, so target-pocket ranking uses a bounded 0 to 1 probe-agreement score and reports a scaled fragment energy estimate alongside the raw sum. Every reported pocket, gate, and coupling link traces to its normal modes and topological transitions in the diagnostic tables, and the composite scores (Pocket quality, Site score, and Lining fit) order those verified physical measurements for inspection.

### Validation against bound crystal contacts

Every predicted residue set is evaluated against heavy-atom contacts computed directly from deposited bound crystal structures (curator PDB SITE records are not used). On each featured target, the reference set comprises all protein residues with a heavy atom within 5.0 Å of a bound small-molecule heavy atom, mapped onto the unbound input numbering^14,17^ (for TEM-1, CBT in 1PZO^3^). Across the 49-protein benchmark cohort, bound crystal structures at 3.5 Å resolution or better are pooled per protein and require both a 5.0 Å heavy-atom contact and more than 1 Å^2^ of solvent-accessible surface loss upon binding (Supplementary Information S5.2). Evaluation tracks three distinct quantities.

- **Strict contact recall**. Fraction of the bound-structure contact shell recovered by a predicted residue set.
- **Spatial proximity**. Fraction of known-contact C*α* atoms within a radius-of-gyration-scaled distance of a predicted residue.
- **Pocket region recall**. Strict contact recall evaluated on the pocket-region lining (with covering-region rank reported separately).

Denominators match prediction scope. Each cohesive pocket is scored against a single bound molecule copy, and each mechanism lining is scored against the union across copies. Precision is omitted because a bound small molecule contacts only the part of the cavity wall it occupies.

### Computing environment and stage timing

All analyses executed as a single compiled Julia process on a standard workstation CPU without GPU acceleration. Wall times in Table 1 and Supplementary Information Fig. S5 measure pipeline-only elapsed time (normal-mode construction, mode-sweep topological detection, and classification/ranking, without figure rendering or one untimed warm-up compilation pass). Below 150 residues classification accounts for most wall time, and above 500 residues mode-perturbation sweeps and persistent homology take the larger share (Supplementary Methods SM.2).

## Data availability

Protein coordinates were obtained from the Protein Data Bank. Curated PocketParser outputs are deposited at Zenodo (https://doi.org/10.5281/zenodo.22127930), including per-target dossiers, region and pocket summary tables, gate-mutagenesis panels, residue provenance records, unperturbed and open-state PDB coordinates, PyMOL and ChimeraX scripts, and published figures for the four featured targets. The archive also includes cohort evaluation tables and anonymous pipeline timing records by chain length (file manifest in Supplementary Information Appendix B). PocketParser source code is proprietary to Montague Bio LLC.

## Acknowledgments

The author thanks Gillian Grindstaff and Nina Otter for helpful discussions that shaped his understanding of topological data analysis.

