## Supplementary Information for "The Cave Behind the Waterfall: Detecting Cryptic Pockets Where Collective Motions Converge"


#### Table of contents



**Contents** **1**

**Supplementary Methods** **2**
- SM.1 Notation and output terms 2
- SM.2 Runtime and memory scaling by chain length 3

**S1. TEM-1 β-lactamase** **3**
- S1.1 Cohesive pockets in PR-4 and inhibitor-copy pairing 3
- S1.2 Enclosure comparison across the two inhibitor-binding pockets 3

**S2. 14-3-3σ** **4**
- S2.1 Cohesive pockets and prospective peptide-selectivity test 4

**S3. NPC2** **5**

**S4. TREM2** **6**
- S4.1 Cohesive pockets, target-pocket shortlist, and prospective tests 6

**S5. Benchmark cohort of 49 unbound proteins** **7**
- S5.1 Protein curation and exclusions 7
- S5.2 Reference contact sets and label-size dependence 8
- S5.3 Covering-region rank and connected-network reach 8
- S5.4 Per-protein recovery table 8
- S5.5 Multi-chain assemblies and subunit interfaces 9
- S5.6 Spatial convergence and comparison with curated site lists 10
- S5.7 Target-pocket selection and bound-molecule mode stiffening 10
- S5.8 Open-state docking and 37 °C simulation controls 11

**S6. Persistence amplification, pipeline overview, and stage timing** **12**

**Appendix B. Archived data files** **14**

**References** **14**



#### Contents

Featured-target dossiers, curated summary tables, open-state coordinates, ChimeraX scenes, and cohort evaluation tables are archived at Zenodo (https://doi.org/10.5281/zenodo.22127930; file manifest in Appendix B).


[*] Email: michaelhawkins@montaguebio.io

| Topic | Section | Figures |
| --- | --- | --- |
| Notation, output terms, and runtime scaling by chain length | SM.1 to SM.2 | none |
| TEM-1 bound inhibitor copies, second-copy pocket, and H11–H12 recovery | S1 | S1 |
| 14-3-3σ TCF199 cavity, pocket classes, and prospective peptide test | S2 | S2 |
| NPC2 sterol tunnel overlap | S3 | none |
| TREM2 crystal-packing check, outer grooves, disulfide-pinned seam, Nasu-Hakola variants, and prospective tests | S4 | none |
| Benchmark cohort curation, label-size dependence, connected-network reach, and spatial convergence | S5 | none |
| Persistence amplification, pipeline overview, and stage timing | S6 | S3 to S5 |
| Archived data files | Appendix B | none |

---

### Supplementary Methods

#### SM.1 Notation and output terms

Every protein in the main text and benchmark cohort ran with identical default settings led by a 30-mode soft-mode sweep of the drug-free input structure (Fig. S4). Per-target dossiers and summary tables are archived at Zenodo (Appendix B).

**Table S1.** Topological and PocketParser output terms (COE-1 denotes event 1, PR-1 pocket region 1, and PR-3 CP-2 cohesive pocket 2 of region 3).

| Term | Definition and output location |
| --- | --- |
| Persistent homology and alpha filtration | Tracks how 1D entrance loops (Betti-1) and 2D enclosed voids (Betti-2) appear and persist across distance scales on C$\alpha$ balls whose Voronoi cells meet[1–3]. By the nerve theorem, alpha Betti-2 classes correspond to genuine enclosed voids[4] |
| Differential persistence and amplification | Difference in persistence between perturbed and unperturbed input states, and the ratio $\text{pers}(H_1^{\text{perturbed}})/\text{pers}(H_2^{\text{input}})$ measuring how strongly an opened entrance ring outlasts the initial sealed void (region summary table) |
| Mechanism | One verified pairwise structural motion such as H11–H12 helix separation or S2–S3 strand breathing (region and pocket summary tables) |
| Coordinated opening event (COE) | Connected network of mechanisms that move together to open one or more pocket regions (region summary table) |
| Pocket region (PR) | Moving neighborhood touched by one coordinated opening event (region summary table) |
| Cohesive pocket (CP) | Drug-sized binding chamber carved from connected concave empty space inside a pocket region (exported open-state PDB files and pocket summary table) |
| Role | Mechanical role of a pocket region (*pocket*, *driven pocket*, *self-opening*, *cooperative*, *driver*, *conformational*, or *ambiguous*) assigned before final ranking (region summary table) |
| Class | Axis-1 topological pocket class (*sealed cavity*, *groove*, *compression*, *reorganization*, or *minimal*) paired with Axis-2 burial tier (pocket summary table) |
| Pocket quality and Motion evidence | Separate region-level summaries of cavity chemistry/enclosure and collective/topological motion support (target dossier and region summary table) |
| Detection score, Site score, and Lining fit | Standalone motion score (*Detection score*), composite drug-site score of a cohesive pocket (*Site score*), and local burial/grip/entrance fit (*Lining fit*) |
| Interaction hot-spot probes | Seven rigid chemical probes (benzene, isobutane, methanol, acetamide, N-methylacetamide, acetate, methylammonium) across 12 orientations per interior grid point, scored with pairwise Gaussian wells ($\sigma = 0.95$ Å, optimal distance $r_i + r_j + 0.35$ Å, steric cutoff $0.80(r_i + r_j)$, depths $-0.26$ aromatic-apolar, $-0.22$ aliphatic-apolar, $-0.13$ other), polar and ionic terms ($-0.95$ H-bond, $-1.35$ ionic), and burial penalties ($+1.35$ neutral polar, $+2.10$ charged) (target-pocket ranking and hot-spot tables) |
| Enclosure state and Entry (Å) | Whether the carved void is *open* to solvent or *sealed* from bulk water (Entry = 0.00 Å). PocketParser excludes harmonic-mode grid volume from druggability and ranking because linear normal modes do not estimate full bound-state volumes for closed pockets and open-groove grids include adjacent surface water. Grid volume counts remain archived in the pocket diagnostics table |
| Consensus wall | Count of lining residues agreed upon across a region's contributing mechanisms (target dossier and region summary table) |

#### SM.2 Runtime and memory scaling by chain length

Featured runs in the main paper span 109 to 263 residues, and scaling across chain lengths is measured on a separate identity-free set of 67 structures spanning 88 to 764 residues (Zenodo Appendix B; per-stage breakdown for the featured targets in Fig. S5). Across all 67 individual runs, pipeline wall time spans 1.0 to 29.1 min (median 5.9 min), and peak resident memory spans 5.0 to 9.1 GB (median 6.7 GB).

**Table S2.** Pipeline cost by chain length across a compute-characterization set.

| Chain length (aa) | n | Median wall (min) | IQR wall (min) | Min–Max wall (min) | NMA (%) | Detection (%) | Classification (%) | Median peak memory (GB) | Max peak memory (GB) |
|---|---|---|---|---|---|---|---|---|---|
| < 150 | 11 | 2.0 | 1.6–2.3 | 1.0–3.8 | 0.04 | 24.50 | 75.46 | 6.2 | 6.9 |
| 150–300 | 29 | 4.7 | 3.0–5.9 | 1.8–8.6 | 0.05 | 32.16 | 67.79 | 6.5 | 7.4 |
| 301–500 | 22 | 14.3 | 10.9–16.3 | 8.1–20.0 | 0.07 | 47.87 | 52.01 | 7.3 | 9.1 |
| > 500 | 5 | 19.5 | 17.6–20.3 | 16.2–29.1 | 0.08 | 57.88 | 42.04 | 7.5 | 9.0 |

A log-log fit of wall time against chain length across the 67 records yields exponent 1.59 ($R^2 = 0.91$). Normal-mode analysis takes under 1 percent of stage time at every size, and topological sweep detection grows with chain length. Peak resident memory spans 5.0 to 9.1 GB (median 6.7 GB), and no GPU is required.

---

### S1. TEM-1 β-lactamase

Unbound **1JWP** (chain A[5]) is evaluated against chain-A heavy-atom contacts within 5.0 Å of inhibitor CBT in bound crystal structure **1PZO**[6]. 1PZO contains two bound CBT molecules that share 6 of 22 union contact residues. CBT 301 sits in the H11–H12 pocket (15 contact residues), and CBT 300 sits along the active-site wall (13 contact residues). Region, pocket, and gate summary tables are in the Zenodo TEM-1 folder (Appendix B).

#### S1.1 Cohesive pockets in PR-4 and inhibitor-copy pairing

| CP | Type | Residues | State | Occlusion | Entry (Å) | Drug | Site score | Mechs |
|---|---|---|---|---|---|---|---|---|
| **CP-1** | sealed | **26** | **open** | 0.62 | 4.20 | **0.81** | **0.75** | **1/1** |

CP-1 (residues **220–229, 252, 254–255, 278–290**, 26 residues) recovers **9/15** contacts of CBT 301 (Fig. S1). The direct H11–H12 separation ranks 4 of 16 standalone mechanisms before region-level coupling and cavity emergence elevate the site. Every cohesive pocket is evaluated against each bound inhibitor copy separately in the pairing matrix below.

| Region / CP | Residues | CBT 300 (n=13) | CBT 301 (n=15) |
|---|---|---|---|
| PR-1 CP-1 | 47 | 1 | 9 |
| PR-1 CP-2 | 43 | 1 | 2 |
| PR-1 CP-3 | 45 | 8 | 10 |
| PR-1 CP-4 | 30 | 0 | 0 |
| PR-2 CP-1 | 41 | 5 | 1 |
| PR-2 CP-2 | 26 | 0 | 0 |
| PR-3 CP-1 | 46 | 1 | 2 |
| PR-3 CP-2 | 47 | 0 | 0 |
| PR-3 CP-3 | 20 | 0 | 0 |
| PR-4 CP-1 | 26 | 2 | 9 |
| PR-5 CP-1 | 50 | 12 | 5 |
| PR-6 CP-1 | 24 | 5 | 6 |

#### S1.2 Enclosure comparison across the two inhibitor-binding pockets

Copy 300 along the active-site wall is matched by PR-5 CP-1 (12/13 contacts). The two matched cohesive pockets show comparable burial (mean burial 0.39 and 0.43) and solid-angle occlusion on opposite faces of the central β-sheet, matching the promoted convergent intersections on TEM-1 (PR-1/PR-4 and PR-1/PR-6 along the H12 face of the H11–H12 pocket and PR-2/PR-5 along the active-site wall). On the target-pocket shortlist, TEM-1’s top non-overlapping cavities rank as Pick #1 PR-2 CP-1 (41 residues), Pick #2 PR-1 CP-3 (45 residues), and Pick #3 PR-1 CP-1 (47 residues).

| Cohesive pocket | Type | Accessibility | Tracks copy | Strict contact hits | Cut ratio | Mean burial | Occlusion, unbound → open |
| --- | --- | --- | --- | --- | --- | --- | --- |
| PR-4 CP-1 | sealed | surface | CBT 301 | 9/15 | 2.47 | 0.39 | 0.62 → 0.62 (depth 0.24) |
| PR-5 CP-1 | minimal | surface | CBT 300 | 12/13 | 0.90 | 0.43 | 0.64 → 0.62 (depth 0.24) |

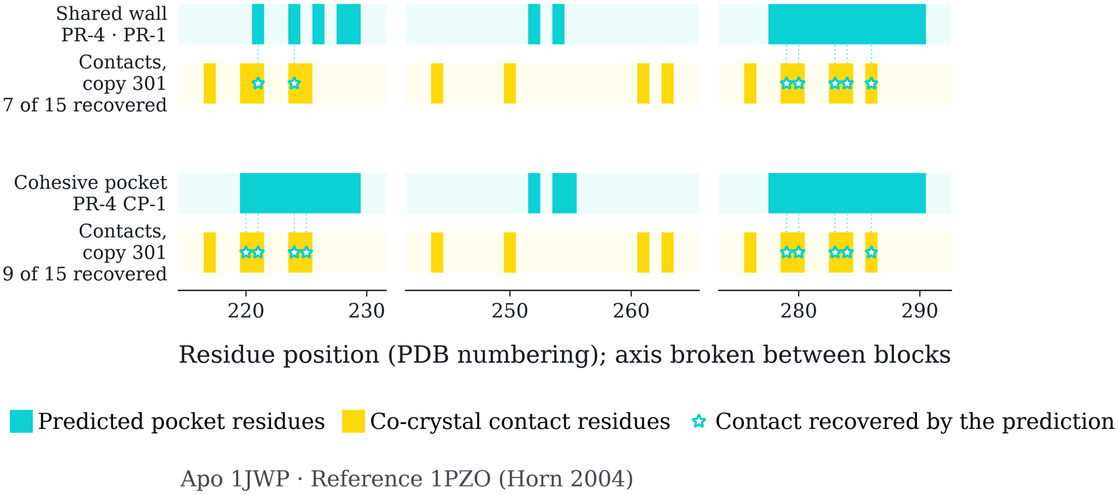


**Fig. S1.** Residue-by-residue contact alignment on unbound TEM-1 (1JWP), evaluated against CBT 301 in the H11–H12 pocket (1PZO). Cyan marks predicted residues, gold marks 5.0 Å heavy-atom contacts mapped onto 1JWP numbering, and stars mark recovered contacts across the shared wall (upper row) and cohesive pocket PR-4 CP-1 (lower row).

---

# S2. 14-3-3σ

Unbound **1YZ5** (chain A[7]; intrachain dimer check in S5.5) is evaluated against fragment TCF199 contacts in bound crystal structure **8R0Z**[8]. Groove region PR-2 (H1–H9, H2–H9, H7–H9) and compact region PR-3 (H5–H7, H8–H9) meet on shared wall 198, 202, 205–206, 213–214, 217, 220–221, 224–225 (9/9 TCF199 contacts; Fig. S2), flanked by PR-2 CP-3 (9/9) and PR-3 CP-2 (9/9; all pockets with nonzero TCF199 overlap are PR-1 CP-1 (3/9), PR-2 CP-2 (1/9), PR-2 CP-3 (9/9), PR-3 CP-2 (9/9), PR-3 CP-3 (3/9), PR-3 CP-4 (2/9), PR-4 CP-1 (2/9), PR-4 CP-2 (2/9), PR-4 CP-3 (4/9)). Stored region links on this chain are PR-2 → PR-1 (0.72), carried by the separation of helices H6 and H7; PR-3 and PR-1 mutual (0.68), carried by the separation of helices H6 and H7; PR-4 and PR-2 mutual (0.72), carried by the separation of helices H7 and H9; PR-2 → PR-5 (0.67), carried by the separation of helices H1 and H9. On the same protein structure, PR-3 and PR-4 carry the sealed-cavity class (PR-3 CP-2, PR-2 CP-3, PR-4 CP-1 in main-text Fig. 3).

#### S2.1 Cohesive pockets and prospective peptide-selectivity test

| CP | Type | Residues | State | Occlusion | Entry (Å) | Drug | Site score | Mechs |
| --- | --- | --- | --- | --- | --- | --- | --- | --- |
| CP-1 | sealed | 13 | open | 0.70 | 3.50 | 0.88 | 0.57 | 2/2 |
| **CP-2** | sealed | **11** | **open** | 0.62 | 4.20 | **0.83** | **0.86** | **2/2** |
| CP-3 | sealed | 12 | open | 0.62 | 4.90 | 0.83 | 0.64 | 2/2 |
| CP-4 | sealed | 37 | sealed | 1.00 | 0.00 | 0.90 | 1.00 | 2/2 |

*Note on sealed sites and volume.* Site score reflects wall enclosure, burial, topological void persistence, and motion agreement (Table S1). Harmonic normal-mode displacements cannot estimate full bound-state open volumes for hidden cavities (descriptive lattice counts remain in the pocket diagnostics table). A sealed cavity with Entry = 0.00 Å (such as CP-4) therefore indicates a well-enclosed buried wall that requires gate opening for solvent access (tested directly by the gate-mutagenesis protocol below) and sits behind solvent-open pockets on the drug-target shortlist.

**Prospective peptide-selectivity and gate-mutagenesis test.** PR-2 and PR-3 co-open in phase (breathing correlation 0.87), and PR-3 CP-2 stays radially decoupled from the central Arg56/Arg129 phosphopeptide clamp (-0.06). Helix 9 forms a shared moving wall between the TCF199 rim pocket and the C-terminal rim of the peptide groove, and the central phosphate clamp breathes independently. In fluorescence-polarization competition assays on wild-type 14-3-3σ, TCF199 analogs expanded into the nested C-terminal chamber (PR-3) should shift affinity for extended Helix-9-contacting client peptides (such as TAZ) and leave short central-clamp phosphopeptides unchanged. On the untested sealed cavity (PR-3 and PR-4), pairing steric gate-lock substitution Thr165Trp with polar-clamp release substitution Glu200Gln or Met155Ala tests cavity access directly by crystallographic soaking or thermal shift.

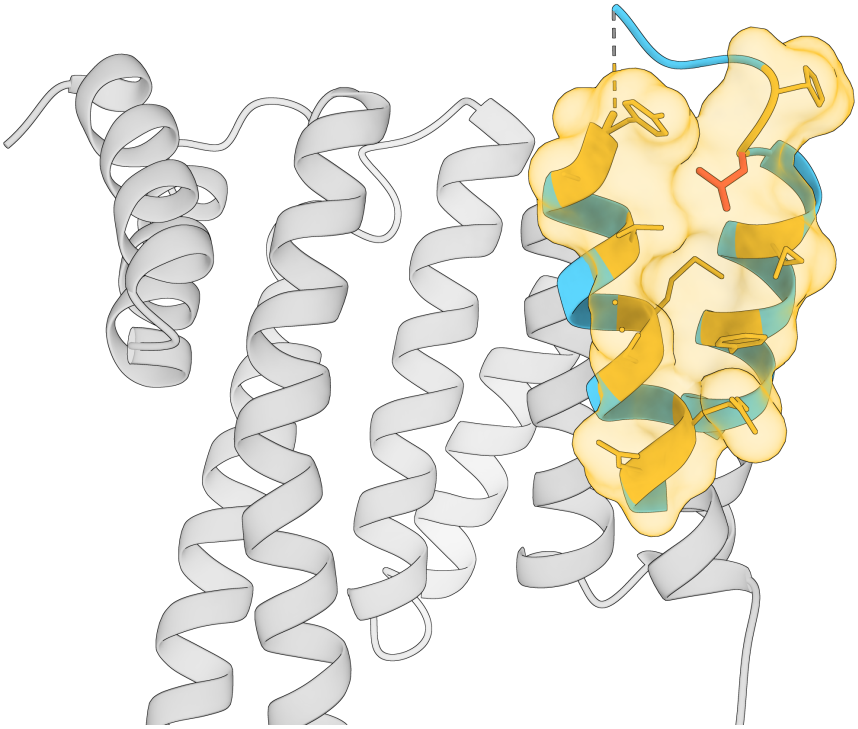

**Fig. S2.** 14-3-3σ two motions reaching the TCF199 fragment cavity on unbound 1YZ5 (chain A). Groove region PR-2 and compact region PR-3 open one connected space meeting on shared wall 198, 202, 205–206, 213–214, 217, 220–221, 224–225 (cyan; 9/9 TCF199 contacts), flanked by PR-2 CP-3 and PR-3 CP-2.

---

#### S3. NPC2

Unbound **1NEP** (chain A[9]) is evaluated against the 22 sterol-tunnel residues defined from cholesterol-3-O-sulfate bound crystal structure **2HKA** (V20, L30, Y36, V38, V55, G57, V59, V64, F66, L94, P95, V96, Y100, P101, I103, V105, V107, W109, W122, I124, I126, V128[10]). Burial-change region PR-1 and strand-breathing region PR-2 meet on a 16-residue shared wall (20, 36–38, 92–94, 105–109, 122–125) covering 9/22 Xu tunnel residues. Cohesive pocket CP-1 (5, 20–31, 35–38, 92–96, 102–109, 122–129, 38 residues) isolates the inner sterol chamber including hydrophobic anchors Trp109 and Trp122 (3D ChimeraX and PyMOL scripts in Zenodo Appendix B).

| Tier | Strict contact hits | Strict contact recall | Pocket region |
| --- | --- | --- | --- |
| Top-ranked CP-1 | 15 / 22 | 0.68 | PR-1 |
| Best-overlap CP-1 (rank 1) | 15 / 22 | 0.68 | PR-1 |

---

### S4. TREM2

On unbound **5UD7** (chain A[11]), PocketParser identifies 6 pocket regions across 5 connected spaces (8 verified mechanisms; PR-6 is conformational and carries no pocket, and PR-2/PR-3 and PR-1/PR-5 share walls). The deposited repeating crystal unit contains six copies of the TREM2 extracellular domain. Neighboring crystal copies pack directly against the outer hydrophobic site and block crystal soaking in 5UD7, placing Phe74 of chain F 3.30 Å from Trp44 and 3.92 Å from Leu71 alongside Met41 of chain D 4.33 Å from Leu69. On a single extracellular domain, PocketParser resolves two outer recognition grooves alongside a disulfide-locked β-sandwich seam homologous to NPC2’s sterol tunnel (main-text Fig. 5). These cover the Trp44/Leu69/Trp70/Leu71 cholecalciferol lining (PR-4 CP-1)[12,13], the neighboring Phe74/Asp86 groove (PR-2 CP-1)[14,15], the NPC2-aligned β-sheet seam (PR-1 CP-1), and the lower Val126 seam strand (PR-5 CP-1) meeting across shared wall Trp50, Arg52, Tyr108 to Cys110, and Arg122 to Lys123. Arg62 sits outside both outer cohesive pockets on the breathing of strands S5 and S9 in PR-3 (coupled to the breathing of strands S3 and S4 in PR-4 at 0.04 versus 0.76 max on TREM2), 4.4 Å from the PR-1 CP-1 lateral seam and 6.4 Å from Trp50 on the shared wall.

#### S4.1 Cohesive pockets, target-pocket shortlist, and prospective tests

##### PR-4 (Dean lining, highlight CP-1)

| CP | Type | Residues | State | Occlusion | Entry (Å) | Drug | Site score | Mechs |
| --- | --- | --- | --- | --- | --- | --- | --- | --- |
| **CP-1** | reorg | **18** | **open** | 0.61 | 5.60 | **0.81** | **0.95** | **1/1** |

##### PR-2 (Asp86 groove, highlight CP-1)

| CP | Type | Residues | State | Occlusion | Entry (Å) | Drug | Site score | Mechs |
| --- | --- | --- | --- | --- | --- | --- | --- | --- |
| **CP-1** | reorg | **24** | **open** | 0.63 | 4.90 | **0.85** | **0.75** | **1/1** |

##### PR-1 (NPC2-aligned β-sheet seam, highlight CP-1)

| CP | Type | Residues | State | Occlusion | Entry (Å) | Drug | Site score | Mechs |
| --- | --- | --- | --- | --- | --- | --- | --- | --- |
| **CP-1** | reorg | **40** | **open** | 0.63 | 2.80 | **0.84** | **0.62** | **2/2** |

##### PR-5 (disulfide-locked lower Val126 β-sheet seam, highlight CP-1)

| CP | Type | Residues | State | Occlusion | Entry (Å) | Drug | Site score | Mechs |
| --- | --- | --- | --- | --- | --- | --- | --- | --- |
| **CP-1** | reorg | **14** | **open** | 0.64 | 3.50 | **0.83** | **0.82** | **1/1** |

##### Target-pocket shortlist

| Shortlist rank | Region / Site | Score | Sphere (Å) | Best probe (kcal/mol) | Low-freq share | Shared-wall partner |
| ---: | --- | ---: | ---: | ---: | ---: | --- |
| #1 | PR-3 CP-1 | 0.74 | 2.49 | -15.67 | 44% | PR-2 CP-1 |
| #2 | PR-5 CP-1 | 0.68 | 2.95 | -14.95 | 38% | PR-1 CP-1 |
| #3 | PR-1 CP-1 | 0.66 | 3.13 | -16.25 | 37% | PR-5 CP-1 |
| #4 | PR-2 CP-1 | 0.37 | 3.36 | -9.91 | 41% | PR-3 CP-1 |
| #5 | PR-4 CP-1 | 0.20 | 3.07 | -10.24 | 20% | standalone |

| Shortlist rank | Region / Site | Score | Sphere (Å) | Best probe (kcal/mol) | Low-freq share | Shared-wall partner |
|---|---|---|---|---|---|---|

**Disulfide-intact 37 °C core-crosslink audit, NPC2 superposition, and Nasu-Hakola core packing.** Sequence-ordered 3D superposition of NPC2 (PDB 2HKA) onto TREM2 (5UD7) reaches a TM-score of 0.52 at 2.8 Å C$\alpha$ RMSD, aligning TREM2 seam residues 50, 52, 104 to 110, and 122 to 126 within 1.5 to 3.5 Å of NPC2's sterol-tunnel wall (Ala53, Val55, Tyr36, Val107, Trp109, Leu111, Cys121, Trp122, and Val20) and placing 2HKA's sterol sulfate 0.6 Å from PR-1 CP-1's top interaction hot spot. Unlike NPC2, which places its disulfides near the outer rim (8.7 to 15.7 Å from the domain center), wild-type TREM2 carries two central core disulfides across shared wall 50, 52, 108–110, 122–123, Cys36–Cys110 (4.3 Å from the domain center) and Cys51–Cys60 (partially photoreduced to 3.37 Å in 5UD7 yet intact in PDB 5ELI and 6Y6C[11,16]). Native disulfide records heal both crosslinks to 2.03 to 2.04 Å throughout drug-free all-atom 37 °C relaxation. With both disulfides intact, lower edge-strand hydrogen bonds along PR-5 CP-1 stay zipped, the buried core remains packed (0.74 to 1.00 Å van der Waals radius), and monomeric opening stops at the PR-1 CP-1 lateral seam (4.01 to 4.59 Å inscribed sphere at 0.90 to 0.98 Å C$\alpha$ RMSD, −6.9 kcal/mol AutoDock Vina ceiling; main-text Fig. 5b).

Every well-characterized Nasu-Hakola missense mutation in the immunoglobulin core hits one of four buried hydrophobic and gating positions securing this seam[17–19]. Buried variants outside the seam, including V27M and A28V[20], mature normally. Shared-wall residue Trp50 sits adjacent to Cys51 (2.6 Å from NPC2 Ala53) to pack the upper core, and W50C opens a 4.2 to 4.4 Å-diameter interior cavity connected directly to the PR-1 CP-1 side mouth across a 2.8 Å-diameter Thr82/Leu97/Tyr108 throat with an inward Cys50 thiol (5.9 to 7.5 Å from Cys36–Cys110), paralleling the cavity-creating p53 Y220C defect[21]. Val126 sits on the PR-1/PR-5 bridge (1.8 Å from NPC2 tunnel gate Val20), and V126G carves a 3.7 to 4.3 Å-diameter buried void 4.4 Å below Trp50 that stays sealed behind intact Trp50 and Tyr108 (1.3 to 1.8 Å neck). Tyr38 sits two residues from Cys36, and Thr66 (2.9 Å from NPC2 Cys74) adds steric bulk in T66M behind gating residue Lys48 and Cys51–Cys60. Therapeutic outcomes on wild-type TREM2 match this disulfide-pinned ceiling. Small molecules targeting the isolated extracellular outer loops plateau near micromolar potency[13–15], and stronger oral clinical agonism required leaving that domain to target the separate TREM2–DAP12 transmembrane helix bundle with VG-3927[22]. Non-CDR stalk-shedding control across the flat PR-5/PR-1 sheet (Thr21, Arg52 to Arg62, Pro102 to Leu107, Gln111, Gly115 to Ala118, and Leu125 to Ala130 in PDB 6Y6C) required a bivalent scFv-4 dimer to reduce shedding by 38%[16].

**Prospective TREM2 mutant-panel tests.** The two outer grooves breathe out of phase (breathing correlation -0.40 between PR-2 and PR-4), predicting negative cooperativity when one pocket is held open. Greven et al. built 28 purified monomeric TREM2 extracellular-domain variants (including W44D/L69D/L71D, L69D/L71D, W70D, D87N, R47H, R62H, and T96K) for biolayer interferometry (BLI)[12], and Dean et al. screened L71D, F74D, L69D, R47H, and T96K against cholecalciferol[13]. Synthetic agonists 4a[14] and T2K-014[15] have not yet been profiled across site-directed mutants. Substitutions D86A, T88A, and shared-wall gate mutant R76A (alongside bulkier gate substitutions W44F/Y or R76W) separate the two outer linings. Selective loss of affinity on W44D/L69D/L71D or W70D places a compound in the cholecalciferol pocket, selective sensitivity to D86A, D87N, or R76A with preserved binding on L69D/L71D places it in the Asp86 groove, and sequential BLI competition against cholecalciferol or apoE4 tests direct competition at the outer surface. Seam mutants W50A, Y108F, and S31W test small-molecule engagement at PR-1 CP-1 without obstructing outer-loop apoE4 binding, and differential thermal-shift ($\Delta T_m$) plus cell-surface maturation and stalk-cleavage assays comparing cavity-creating Nasu-Hakola variant W50C[18,19] against sealed-void V126G and steric-clash T66M controls[17] test allele-selective covalent and non-covalent chaperone rescue (with binding footprints measurable by $^{15}N$ HSQC NMR or HDX-MS).

---

### S5. Benchmark cohort of 49 unbound proteins

All cohort statistics in the main text (*Spatial convergence and pocket recovery across 49 unbound proteins*) and below are computed from the archived `labeled_cohort` evaluation tables (Appendix B).

#### S5.1 Protein curation and exclusions

The benchmark cohort comprises 49 unbound structures (88 to 764 residues across 40 families at 40 percent sequence identity; 38 from CryptoSite and 11 from single bound crystal structures, including 3 mutant inputs Cys10-sulfonated transthyretin, DHFR type 1, and Thiamin phosphate synthase). Structures that already carry a bound molecule in the input file or fail coordinate checks are excluded below. Each protein ran on a single chain under the default 30-mode protocol without access to reference contacts (on NPC2, the uniform bound-structure rule yields a 20-residue set alongside the 22-residue Xu tunnel set in S3).

| Protein | PDB | Reason |
|---|---|---|
| AMPA receptor (10 nM BRW soak) | 1MY1 | duplicate protein already represented by 1MY0 |
| Aspergillus fumigatus chitinase B1 | 3CHE | ligand-bound input |
| Bovine chymotrypsinogen A | 2CGA | source benchmark entry lists no binding-site residues |
| Copper amine oxidase | 2WGQ | ligand-bound input |
| Exodeoxyribonuclease I | 1FXX | ligand-bound input |
| PTP1B | 2HNP | duplicate protein already represented by 2CM2 |
| SARS-CoV-2 Mpro | 6Y2E | only co-crystal is a covalent active-site peptide inhibitor, so the contact-derived label is one residue and does not describe a cryptic site |

#### S5.2 Reference contact sets and label-size dependence

Bound crystal structures at 3.5 Å or better are pooled per protein (20 median bound structures on CryptoSite entries). A residue enters the reference set when it loses more than 1 $Å^2$ of all-atom solvent-accessible surface upon binding and places a heavy atom within 5.0 Å of a small-molecule heavy atom (ignoring waters, ions, buffer/cryoprotectant molecules, UNK, ABA, and molecules under five heavy atoms[23,24]). Pooled crystal sets merge multiple sub-sites across a protein (10 proteins exceed 25 percent of the chain, up to 46 percent). Cohesive pockets recover a consistent absolute contact count (median 12, range 3 to 33), so fractional recall scales inversely with label size (Spearman -0.63).

**Table S3.** Recall by reference-label size across the 49-protein cohort. Labels span up to 46 percent of the protein chain (median 13 percent). The final column counts proteins where one pocket region holds at least half of the reference label (36 in total).

| Label size (residues) | Proteins | Mean recall | Median residues recovered | One region holds half the label |
|---|---|---|---|---|
| 20 or fewer | 13 | 0.58 | 8 | 11 of 13 |
| 21 to 40 | 16 | 0.44 | 12.5 | 13 of 16 |
| 41 to 70 | 16 | 0.34 | 18.5 | 11 of 16 |
| Over 70 | 4 | 0.14 | 15 | 1 of 4 |

#### S5.3 Covering-region rank and connected-network reach

Under the strict covering-region criterion (one region holding at least half of the reference contacts and placing half within 8 Å on the unbound backbone), covering rank is 1 on 24 of 49, top two on 32 of 49, and top three on 35 of 49 (mean rank 1.47). All 13 of the 13 non-covering proteins fail the pooled residue-fraction leg, and 10 still hold at least one-third of the label. Across all 49 proteins, the region with the largest contact overlap ranks first on 27 and in the top three on 43. From the top one, three, or five regions on the connected map, shared connected open space and printed driver links reach the known site across 49 proteins as shown below.

**Table S4.** Reaching the known site from the first one, three, or five pocket regions on the connected mechanical map, comparing isolated inspection against shared connected space or printed driver links across the protein (median 5 regions per protein).

| Starting point on the map | Holds the site in isolation (of 49 proteins) | Reached via shared open space (of 49) | Reached via a printed driver link (of 49) |
|---|---|---|---|
| Top 1 pocket region | 26 | 41 | 43 |
| Top 3 pocket regions | 43 | 48 | 49 |
| Top 5 pocket regions | 49 | 49 | 49 |

#### S5.4 Per-protein recovery table

Proteins are sorted alphabetically, with both maximum and median pocket RMSD reported across pooled bound crystal structures.

| Protein | PDB | Length | Reference | Recovered | Region rank | RMSD max (Å) | RMSD median (Å) |
|---|---|---|---|---|---|---|---|
| 1-deoxy-D-xylulose-5-phosphate reductoisomerase | 1K5H | 398 | 57 | 8 | 2 | 6.93 | 5.07 |
| 6-hydroxymethyl-7,8-dihydropterin pyrophosphokinase | 1HKA | 158 | 36 | 10 | 4 | 3.66 | 1.84 |
| AKT1 | 7APJ | 385 | 12 | 7 | 3 | 7.66 | 7.66 |
| AMPA receptor (100 nM BRW soak) | 1MY0 | 258 | 51 | 8 | 1 | 13.90 | 0.42 |
| Adenylate kinase | 4AKE | 214 | 58 | 12 | none | 8.07 | 5.97 |
| Adipocyte lipid-binding protein | 1ALB | 131 | 50 | 23 | 1 | 3.87 | 0.47 |
| BACE (beta-secretase) | 1W50 | 378 | 107 | 9 | none | 22.17 | 18.86 |
| BCR-ABL | 1OPK | 449 | 20 | 8 | 1 | 13.65 | 13.65 |
| Bcl-xL | 1MAZ | 143 | 18 | 3 | 2 | 1.52 | 1.52 |
| Beta-lactoglobulin | 1BSQ | 162 | 47 | 21 | 1 | 1.21 | 0.35 |
| Biotin carboxylase | 1BNC | 433 | 37 | 8 | 1 | 5.42 | 3.07 |
| Chicken liver basic fatty acid-binding protein | 1TVQ | 125 | 57 | 31 | 1 | 3.93 | 3.78 |
| Cys10-sulfonated transthyretin | 2H4E | 114 | 35 | 9 | 2 | 2.15 | 0.14 |
| DHFR type 1 | 2W9T | 159 | 30 | 21 | 1 | 1.90 | 1.90 |
| Elongation factor Tu | 1EXM | 403 | 41 | 11 | 2 | 2.99 | 0.17 |
| Fructose-1,6-bisphosphate aldolase | 1ZAH | 363 | 30 | 15 | 1 | 9.47 | 0.33 |
| Glutamine phosphoribosylpyrophosphate amidotransferase | 1ECJ | 492 | 64 | 12 | none | 5.84 | 0.33 |
| Glycolipid transfer protein | 1SWX | 198 | 55 | 28 | 1 | 2.11 | 1.42 |
| HIV-1 reverse transcriptase | 1DLO | 556 | 8 | 7 | 3 | 1.00 | 1.00 |
| HSP90 N-terminal domain | 1YES | 213 | 14 | 10 | 1 | 0.54 | 0.54 |
| Heme oxygenase-1 | 1NI6 | 223 | 51 | 23 | 2 | 1.49 | 0.82 |
| Hepatitis C Virus Polymerase | 2BRK | 512 | 109 | 22 | none | 1.39 | 0.83 |
| Inositol monophosphatase | 1IMF | 264 | 21 | 13 | 2 | 3.26 | 1.74 |
| Interleukin-2 | 1M47 | 122 | 13 | 10 | 1 | 0.38 | 0.38 |
| KRAS G12C | 4L8G | 157 | 17 | 8 | none | 0.59 | 0.59 |
| Kynurenine aminotransferase II | 2QLR | 424 | 47 | 24 | 3 | 1.01 | 0.36 |
| Leishmania pyruvate kinase | 1PKL | 498 | 59 | 10 | none | 4.07 | 0.35 |
| MEK1 allosteric site | 3EQI | 315 | 33 | 18 | 2 | 0.70 | 0.70 |
| Methane monooxygenase hydroxylase | 1XMG | 510 | 51 | 17 | 1 | 0.56 | 0.24 |
| NPC2 | 1NEP | 130 | 20 | 14 | 1 | 1.04 | 1.04 |
| Nucleotide-free myosin II motor domain | 2AKA | 764 | 122 | 10 | none | 17.59 | 2.85 |
| PD-L1 | 4Z18 | 212 | 9 | 5 | 1 | 0.19 | 0.19 |
| Pneumococcal phage Cp-1 endolysin | 1H09 | 338 | 15 | 4 | none | 0.26 | 0.22 |
| Prethrombin-2 | 1HAG | 295 | 36 | 10 | 1 | 12.99 | 1.87 |
| Protein tyrosine phosphatase 1B | 2CM2 | 284 | 110 | 20 | 1 | 2.33 | 0.28 |
| Pyruvate dehydrogenase kinase isoform 1 | 2Q8F | 365 | 39 | 16 | none | 0.42 | 0.27 |
| Ribonuclease A | 1RHB | 124 | 33 | 22 | 1 | 0.40 | 0.25 |
| Ricin A chain | 1RTC | 268 | 38 | 10 | none | 0.59 | 0.27 |
| SARS coronavirus main proteinase | 1UK2 | 302 | 68 | 21 | none | 14.35 | 0.84 |
| SHP2 | 4DGP | 499 | 13 | 12 | 1 | 0.29 | 0.29 |
| Serotonin N-acetyltransferase | 1B6B | 168 | 26 | 6 | 1 | 2.73 | 2.70 |
| Serum transferrin N-terminal lobe | 1BP5 | 334 | 43 | 20 | 1 | 19.34 | 2.62 |
| Shikimate kinase | 2IYT | 175 | 33 | 33 | 1 | 8.10 | 6.14 |
| Thiamin phosphate synthase | 1G4E | 220 | 25 | 12 | 2 | 0.69 | 0.54 |
| Tie2 Kinase Domain | 1FVR | 300 | 21 | 5 | 1 | 5.64 | 1.76 |
| Toluene 4-monooxygenase effector protein | 2BF3 | 88 | 13 | 9 | 1 | 6.22 | 3.11 |
| Uninhibited Human Mmp-8 | 2OY4 | 157 | 40 | 13 | none | 10.42 | 0.25 |
| p38 | 2ZB1 | 345 | 63 | 13 | none | 3.65 | 0.72 |
| p53 Y220C | 6SHZ | 198 | 12 | 5 | 1 | 0.38 | 0.38 |

#### S5.5 Multi-chain assemblies and subunit interfaces

Deposited biological-assembly transforms classify 32 cohort proteins as single-chain proteins with intrachain sites, 6 as multi-chain assemblies whose binding site lies wholly within one chain, and 11 as sites within 8 Å of a partner subunit.

In the deposited 14-3-3σ homodimer (chains A and B), the 46-residue groove lining places 0 of 46 residues within 4.5 Å of the partner subunit, confirming an intrachain pocket away from the dimer interface (44 of 46 residues recovered on chain A and 44 of 46 on chain B, including 6 of 9 TCF199 contacts from one normal-mode run).

#### S5.6 Spatial convergence and comparison with curated site lists

Pairwise convergence flags are computed before any bound contacts are joined across 49 proteins (440 region pairs). Spatial convergence patterns (*space fan-in*, *same-space routes*, *nested alcoves*, and *shared-wall agreement*) enrich strongly in the known binding area over random-pair permutation nulls, and *directed access* and *gate corroboration* sit at chance. Proteins carrying *same-space routes* show higher median cooperative quality (0.58 versus 0.38) at comparable lining size (64 versus 57 residues).

| Convergence pattern | Targets | Top-3 touch (null) | Covering top-3 (null) | Flagged pairs touching covering (random-pair null) | Flagged pairs in covering area (random-pair null) |
|---|---|---|---|---|---|
| Same-space routes | 41 | 100% (99%) | 85% (64%) | 47% (49%) | 86% (56%) |
| Nested alcoves | 15 | 100% (99%) | 80% (48%) | 50% (38%) | 75% (45%) |
| Directed access | 42 | 100% (99%) | 86% (60%) | 39% (47%) | 41% (47%) |
| Gate corroboration | 48 | 100% (99%) | 88% (65%) | 41% (52%) | 42% (47%) |
| Shared-wall agreement | 44 | 100% (99%) | 86% (63%) | 48% (48%) | 73% (51%) |
| Space fan-in | 28 | 100% (99%) | 79% (56%) | 39% (39%) | 89% (63%) |

On the 12 proteins that also appear in published hand-curated cryptic-site lists, the curated and 5 Å bound-structure labels name the same site on 12 of 12 proteins (at least half of the shorter residue list contained in the other).

| Protein | PDB | Curated residues | Derived residues | Shared | Same site | Centroid gap (Å) | Covering rank, derived | Covering rank, curated |
|---|---|---|---|---|---|---|---|---|
| AKT1 | 7APJ | 24 | 12 | 12 | yes | 4.9 | 3 | none |
| BCR-ABL | 1OPK | 8 | 20 | 5 | yes | 8.0 | 1 | 1 |
| Bcl-xL | 1MAZ | 14 | 18 | 10 | yes | 3.0 | 2 | 1 |
| HIV-1 reverse transcriptase | 1DLO | 10 | 8 | 4 | yes | 2.8 | 3 | 4 |
| HSP90 N-terminal domain | 1YES | 13 | 14 | 8 | yes | 2.6 | 1 | 1 |
| Interleukin-2 | 1M47 | 12 | 13 | 11 | yes | 0.9 | 1 | 1 |
| KRAS G12C | 4L8G | 8 | 17 | 6 | yes | 10.1 | none | 1 |
| MEK1 allosteric site | 3EQI | 15 | 33 | 11 | yes | 7.5 | 2 | 2 |
| NPC2 | 1NEP | 22 | 20 | 14 | yes | 3.7 | 1 | 1 |
| PD-L1 | 4Z18 | 15 | 9 | 9 | yes | 2.2 | 1 | 2 |
| SHP2 | 4DGP | 18 | 13 | 8 | yes | 6.7 | 1 | 1 |
| p53 Y220C | 6SHZ | 29 | 12 | 9 | yes | 7.2 | 1 | 1 |

#### S5.7 Target-pocket selection and bound-molecule mode stiffening

Target-pocket selection ranks individual cohesive pockets across each protein after three-dimensional cavity carving, combining multi-route spatial convergence with cavity clearance, multi-probe interaction hot spots, and soft-mode variance share from fixed physical criteria without supervised training. A shortlist pick counts as a hit when its lining (with any grouped connected-space partner) shares at least three residues or at least 25 percent of the bound-structure reference set. Pooled multi-crystal CryptoSite entries (36 proteins) carry reference labels spanning up to 46 percent of the chain (S5.2), raising the size-matched random 3D $C\alpha$ patch baseline to 60 percent on those 36 targets (55 percent across all 49 proteins; shortlist 82 percent at Budget 1, exact binomial $p < 0.0001$). Single-crystal reference targets (13 proteins, each labeled from one bound structure) have a 39 percent grouped-footprint patch baseline versus 69 percent observed (9 of 13), and a 35 percent single-pocket footprint baseline (23-residue median) versus 62 percent observed (8 of 13). Under a stricter core-overlap threshold requiring at least 25 percent of all reference contacts across the 49 proteins, random patches drop to 26 percent against 39 percent observed (19 of 49). Benchmark labels mark a single cryptic ligand on each protein and leave orthosteric active sites and cofactor pockets unlabeled; 85 unlabeled pockets across the 49 proteins (a median of 1 and mean of 1.7 per protein) fall within the 15th to 85th percentile physical envelope of solved drug sites and remain candidate pockets unless they fail structural checks.

| Pocket selection method | Budget 1 (top pocket) | Budget 2 (non-overlapping) | Budget 3 (non-overlapping) |
| --- | --- | --- | --- |
| Raw pipeline region order | 30 / 49 (61%) | 43 / 49 (88%) | 45 / 49 (92%) |
| Scalar convergence without 3D probe or mode variance | 33 / 49 (67%) | 44 / 49 (90%) | 46 / 49 (94%) |
| Size-matched random 3D surface patches (1,000 trials/protein) | 26.8 / 49 (55%) | 37.0 / 49 (76%) | 40.9 / 49 (84%) |
| Target-pocket shortlist (3D hot-spot and convergence ranker) | 40 / 49 (82%) | 45 / 49 (92%) | 46 / 49 (94%) |

Mode stiffening was measured across 99 solved bound structures aligned onto 45 unbound cohort proteins (50 synthetic drugs and lead inhibitors, 14 crystal-soak fragments of 16 or fewer heavy atoms, and 35 natural substrates, cofactors, and lipids). Each bound molecule was projected onto the unbound normal modes of its matched pocket to evaluate Boltzmann-weighted pocket opening variance quenched, functional coupling quenched toward the coupled site, and opposing-wall contact across the cavity. Across primary bound structures, 38% place a heavy atom within 2.8 Å of the top predicted interaction hot spot, and a median of 30% of contacted residues lie on rigid-floor or shared-wall core positions.

| Physical comparison | Group 1 median | Group 2 median | Rank correlation | Two-sided Mann-Whitney $p$ |
| --- | --- | --- | --- | --- |
| Synthetic drugs (n = 50) vs. crystal-soak fragments (n = 14) on $Q_{\text{var}}$ | 16.0% | 1.4% | 11.4 times higher median | 0.0056 |
| Synthetic drugs (n = 50) vs. natural substrates and lipids (n = 35) on $Q_{\text{var}}$ | 16.0% | 8.6% | Residue leverage $\rho = 0.70$ | 0.24 |
| Opposing-wall bridging (n = 31) vs. single-wall contact (n = 14) on $Q_{\text{var}}$ | 13.8% | 0.7% | Wall-bridging span $\rho = 0.69$ | 0.025 |
| Opposing-wall vs. single-wall contact, size-controlled (18+ heavy atoms; per heavy atom) | 16.9% (0.60%/atom) | 2.2% (0.04%/atom) | Partial $\rho_{\text{jaw}\mid N} = 0.65$, $\rho_{\text{lev}\mid N} = 0.67$ | partial $p < 0.0001$ |
| Opposing-wall bridging vs. single-wall contact on functional coupling quenched | 10.1% | 0.0% | Coupling vs. $Q_{\text{var}}$ $\rho = 0.97$ | 0.053 |

#### S5.8 Open-state docking and 37 °C simulation controls

We tested whether exported PocketParser open-state coordinates and 3D pharmacophore queries accommodate known bound molecules without using bound crystal structures. Three proteins span distinct pocket types in the summary table below. TEM-1 $\beta$-lactamase (unbound 1JWP to bound 1PZO, inhibitor CBT) tests a closed inter-helix pocket with intact Cys77–Cys123. 14-3-3$\sigma$ (unbound 1YZ5 to bound 8R0Z, fragment TCF199) tests a disulfide-free surface rim that already carries a shallow indentation in the unbound crystal. NPC2 (unbound 1NEP to bound 2HKA, cholesterol-3-O-sulfate C3S) tests a sealed $\beta$-sandwich sterol tunnel with three intact peripheral disulfides. Narrow pockets (opening radius below 3.0 Å) underwent disulfide-locked drug-free relaxation at 37 °C along exported opening modes, followed by 3D pharmacophore screening against 10 to 12 property-matched decoys (fingerprint similarity below 0.25), AutoDock Vina ensemble docking against the closed unbound structure, and 37 °C solvated molecular dynamics. Disulfide-locked 37 °C OpenMM relaxation and ensemble rescoring complete in roughly 10 to 15 minutes per pocket on a standard workstation without cluster-scale enhanced sampling.

| System (unbound → bound, small molecule) | Pocket type | Open vs. unbound geometry (backbone RMSD to bound) | 3D pharmacophore screen (active rank / AUROC) | Vina open vs. unbound box [bound redock] | 37 °C MD interaction energy / pose drift [top-1 RMSD; bound redock] |
| --- | --- | --- | --- | --- | --- |
| TEM-1 (1JWP → 1PZO, CBT) | Closed H11–H12 pocket (PR-1 CP-1 and PR-4 CP-1) | H11–H12 gap 7.85 → 12.00 Å vs. 11.31 Å bound, Cys77–Cys123 2.04 Å, 0.73 Å backbone drift (1.07 Å) | 1 / 11 (1.000) | −6.65 vs. −6.09 kcal/mol (+0.56 kcal/mol; flex +1.09 kcal/mol) [−7.57 kcal/mol] | −19.37 kcal/mol / 1.58 Å [5.36 Å open, best 3.97 Å; bound 2.60 Å] |
| 14-3-3σ (1YZ5 → 8R0Z, TCF199) | Surface-accessible rim (PR-3 CP-2 and PR-2 CP-3) | Unwidened (4.44 Å radius, 9 / 9 crystal contacts, 0.80 Å) | 1 / 13 (1.000, pinned 1 / 12, 1.000) | −4.34 vs. −5.08 kcal/mol (−0.74, pinned −0.42 kcal/mol) [−5.74 kcal/mol] | −11.15 kcal/mol / 2.37 Å [4.27 Å open, 4.10 Å MD top-3; bound 3.78 Å] |
| NPC2 (1NEP → 2HKA, C3S) | Sealed sterol tunnel (PR-2 CP-1 and PR-1 CP-1/2) | 22 / 22 tunnel residues + Trp109/Trp122, 3 / 3 disulfides 2.02–2.04 Å, 2,036 open voxels (1.52 Å) | n/a (rigid 16 Å sterol excluded from rigid match) | −6.12 vs. −5.04 kcal/mol (+1.08 kcal/mol; interior clash +8.46 kcal/mol) [−11.28 kcal/mol] | −14.92 kcal/mol / 2.10 Å [17.50 Å, best 14.09 Å; bound top-1 flip 10.18 Å, best-of-20 2.52 Å] |

Four conclusions follow from these controls. First, on pockets and tunnels sealed in the unbound crystal (TEM-1 and NPC2), disulfide-intact 37 °C relaxation widens the pocket without covalent distortion. On TEM-1, parting H11 and H12 improves docking over the unbound crystal (with further gain when gate side chains are kept flexible), ranks inhibitor CBT first in 3D pharmacophore screening, and maintains a stable complex at 37 °C. Unconstrained box docking on a closed protein can mask interior crowding whenever Vina places molecules on exterior surface grooves touching the box boundary. On NPC2, an exterior-accessible box gives a deceptive negative score on the closed crystal even though placing C3S inside the sealed 1NEP tunnel produces a $+8.46$ kcal/mol steric clash that clears to $-6.12$ kcal/mol in the widened tunnel.

Second, on a rim pocket that already forms a shallow indentation in the unbound crystal (14-3-3$\sigma$), PocketParser retains the unbound coordinates because the unperturbed pocket already clears the 3.0 Å widening threshold, and that structure still ranks TCF199 first in 3D pharmacophore screening without inflating open-over-unbound Vina scores. Third, rigid-receptor Vina scores alone struggle to separate cross-wall binders from rim-touching decoys, and 37 °C solvated dynamics paired with opening-variance quenching ($Q_{\text{var}}$) separates them cleanly. Across 24 compounds simulated at 37 °C in the unbound 14-3-3$\sigma$ H8–H9 pocket, top cross-wall binders stay within 1.43 to 1.93 Å drift, reach $-19.72$ to $-21.55$ kcal/mol solvated binding energy, and quench 26% to 36% of opening variance across seven to eight modes. Static decoys drift 2.95 to 4.01 Å at 37 °C with weak or unfavorable binding energies ($-6.28$ to $+0.69$ kcal/mol) and quench only 11% to 14% of opening variance.

Fourth, these controls mark the physical limits of harmonic open-state coordinates. On TEM-1 and 14-3-3$\sigma$, rigid open-state docking places the small molecule inside the true pocket at coarse heavy-atom pose resolution, reflecting ligand symmetry flips and unrelaxed side-chain packing (self-redocking TCF199 into bound crystal 8R0Z itself gives 3.78 Å top-1 RMSD). On NPC2, fitting the elongated 467 Da sterol requires loop remodeling (4.65 Å shift across loop 97–101 including Tyr100 and 2.63 Å across loop 66–69 between 1NEP and 2HKA) beyond drug-free normal-mode widening. Exported PocketParser structures therefore serve as starting coordinates and collective variables for induced-fit simulation and compound triage, and atomistic bound-state refinement remains necessary for final pose accuracy.

---

### S6. Persistence amplification, pipeline overview, and stage timing

---

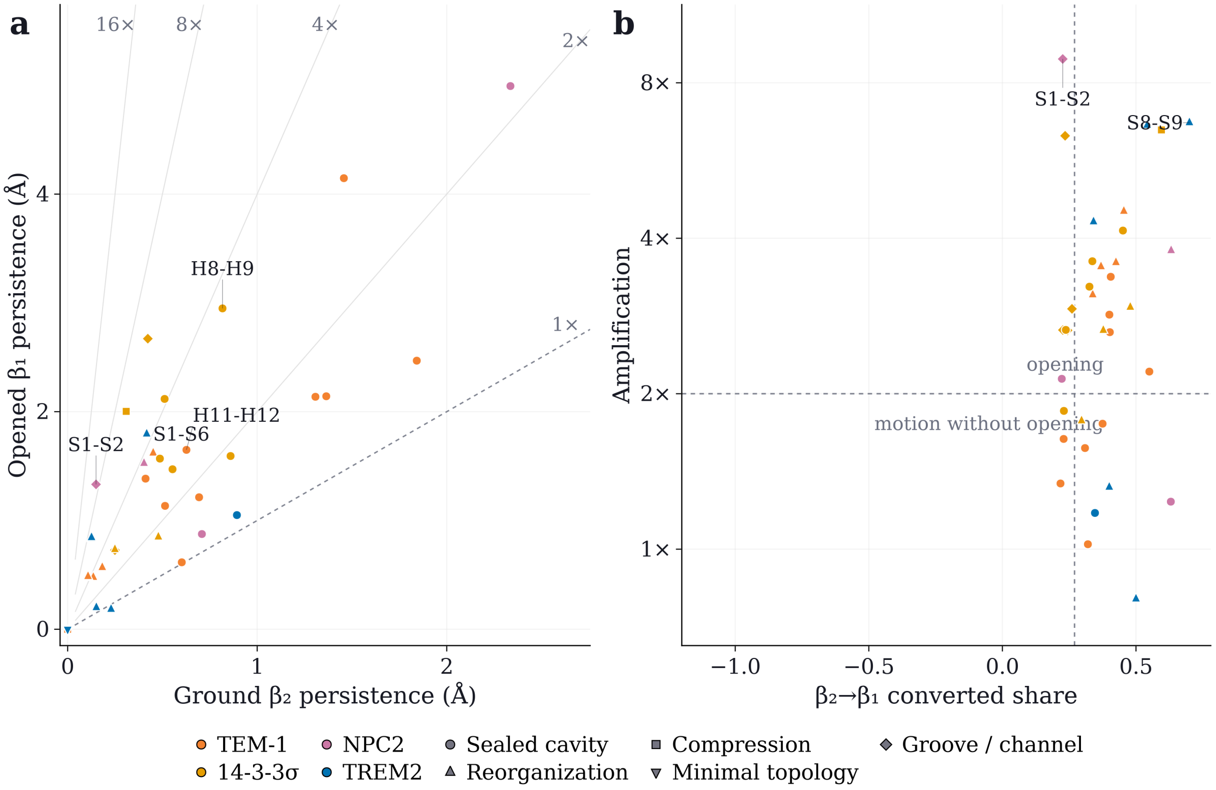


**Fig. S3.** Opening transitions versus persistence amplification across every retained mechanism on TEM-1, 14-3-3σ, NPC2, and TREM2. (a) Initial input $β_2$ persistence against opened $β_1$ persistence (dashed line marks 1×; guides mark 2×, 4×, 8×, and 16×). (b) Opening-transition count against $\log_2$ amplification, colored by protein and shaped by topological class.

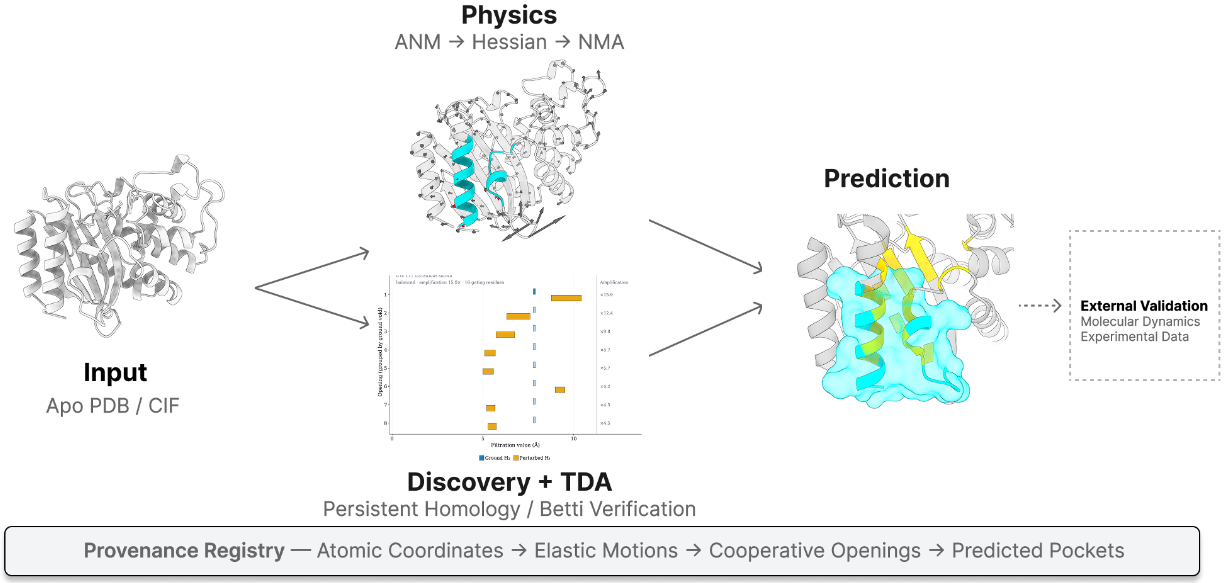


**Fig. S4.** PocketParser pipeline. A single unbound PDB structure flows through normal-mode analysis, topological verification, cooperative network assembly, and pocket ranking to produce deterministic drug-sized sites with full provenance. Bound crystal structures and literature contacts enter only during external evaluation (dashed box).

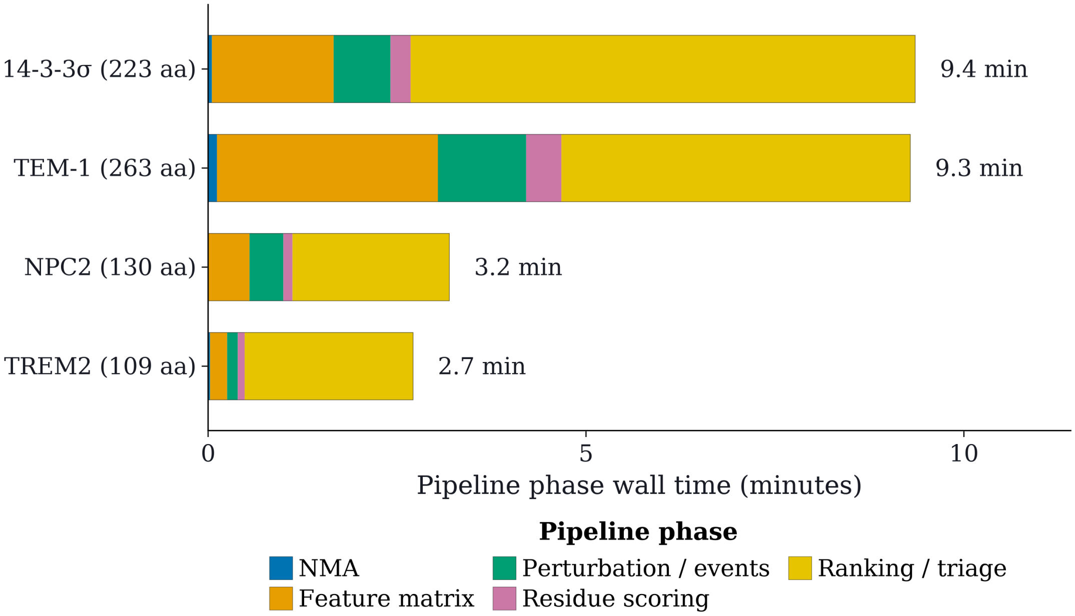


**Fig. S5.** Computational efficiency. Pipeline wall time in minutes by stage for the four featured targets on a standard CPU (matching main-text Table 1; these runs executed alongside full figure and deliverable generation, and SM.2 measures dedicated standalone runs).

### Appendix B. Archived data files

The Zenodo data archive (https://doi.org/10.5281/zenodo.22127930) provides one curated folder per featured target (TEM-1, 14-3-3σ, NPC2, TREM2), cohort evaluation tables (labeled_cohort directory), and anonymous pipeline timing records (benchmarks directory).

| Role | Files |
| --- | --- |
| Target dossier | Scientist and medicinal-chemistry dossier (report.md) for each featured protein |
| Curated summary tables | Post-3D ranked pocket shortlist (target_pocket_ranking.tsv), 20-column region summary (region_summary.tsv), 26-column binding-site summary enriched with post-3D pick ranks and pocket classes (pocket_summary.tsv), ranked gate-mutagenesis prescriptions (gate_mutagenesis_panel.tsv), per-residue provenance (residue_provenance.csv), and TEM-1 reference contacts (tem1_ground_truth.json) |
| Coordinates and 3D scenes | Unperturbed input PDB coordinates (B-factor = pocket score), multi-model open-state and shared-wall PDB coordinates, and interactive PyMOL (.pml) and ChimeraX (.cxc) scene scripts for all paper-cited sites |
| Published figures | Main-text and supplementary PNG/SVG panels for TEM-1, 14-3-3σ, NPC2, and TREM2 (including the 2-panel TREM2 outer-groove and disulfide-pinned side-pocket views and the full-surface TREM2 region census) |
| Benchmark cohort and timing | Labeled-cohort evaluation tables (targets, pockets, reference contact sets, exclusions, convergence, triage, ranking, label and assembly audits, bound-structure mode-quenching tables, and pocket-selection evaluations) and anonymous pipeline timing tables (source of SM.2) |

---
